# Closed, open, and missed: contact transitivity reveals chromatin geometry and recovery efficiency in single-cell Hi-C

**DOI:** 10.64898/2026.12.11.773309

**Authors:** Anastasia Chervinskaya, Vladislav Mityukov, Sergey V. Ulianov, Kirill E. Polovnikov

## Abstract

How many spatial contacts between genomic loci are actually recovered by single-cell Hi-C? Answering this question is challenging because the absence of a detected contact may reflect either spatial separation between loci or incomplete experimental recovery. Chromatin imaging provides an independent reference for identifying spatial contacts at any chosen distance threshold, but the effective distance over which Hi-C captures contacts is generally unknown. Here, we show that these two aspects of contact detection can be disentangled using a higher-order contact statistic—transitivity, which measures how often two loci in contact with a third locus are also in contact with each other. Under independent contact recovery, the fraction of pairwise contacts and transitivity depend differently on the capture radius but scale identically with the recovery probability. By combining these two statistics from chromatin imaging and single-cell Hi-C, we jointly infer the effective capture radius and the contact recovery probability without assuming a particular model of chromatin organization. Applied to three single-cell Hi-C datasets of mouse embryonic stem cells at 5-kb resolution using a common spatial reference, our method yields contact recovery probabilities ranging from approximately 7% to 28%, suggesting that the vast majority of spatial contacts remain undetected in Hi-C experiments. More generally, our work demonstrates how higher-order contact statistics can be used not only to infer chromosome organization but also to quantify how faithfully experimental methods capture it.

## Introduction

Chromosome conformation capture and spatial imaging provide complementary views of chromatin organization. Single-cell Hi-C records pairs of genomic fragments recovered through proximity ligation, whereas multiplexed fluorescence in situ hybridization (FISH) measures the spatial positions of multiple loci within individual chromatin traces [1–3]. Sparsity is a common feature of biological interaction networks, ranging from neuronal connectomes to chromatin contact networks [4, 5], and poses fundamental challenges for statistical inference [6–9]. In single-cell Hi-C, contact sparsity presents an additional challenge [10, 11]: the absence of a recorded contact does not necessarily imply that two genomic loci are spatially separated, but may instead reflect incomplete experimental recovery. Interpreting single-cell contact maps therefore requires an understanding of two distinct characteristics of contact detection: the spatial range over which contacts can be captured and the probability of recovering a contact within this range.

A major difficulty in distinguishing these two characteristics is that the spatial scale of contact detection in Hi-C is generally unknown [12, 13]. The dependence of the contact recovery probability on spatial separation can be described by a spatial capture kernel. A commonly used approximation in polymer models is a hard-cutoff (Heaviside) kernel, in which two loci are considered to be in contact if their spatial separation does not exceed a certain threshold, referred to as the capture radius. This radius can be estimated by maximizing the correlation between imaging-derived proximity maps and Hi-C contact maps [14, 15], or by comparing experimental contact frequencies with predictions of polymer models [16]. The hard cutoff should be interpreted as an effective approximation to the spatial selectivity of contact detection rather than as a strict physical boundary beyond which ligation is impossible.

A physically motivated alternative has recently been proposed by Polovnikov and Starkov [17], who derived a Gaussian capture kernel by combining the statistics of restriction fragmentation with Gaussian polymer statistics at the scale of individual fragments. Its characteristic spatial scale is determined by the typical restriction fragment length and may be further renormalized by fragment mobility and crosslinking conditions. Similar kernels have previously been introduced on an ad hoc basis in modeling studies [18]. Although these approaches characterize the spatial selectivity of contact detection, they do not establish the absolute probability of recovering a spatial contact, which remains inaccessible from normalized Hi-C contact frequencies alone [17, 19, 20].

Indeed, even when two genomic loci are sufficiently close in space, their contact may not be recovered experimentally. Formaldehyde concentration and temperature influence crosslinking efficiency [21]; digestion and ligation conditions affect the number and types of valid contacts [20, 22]; and ligation itself depends on fragment-end properties and fragment mobility in addition to spatial proximity [23]. Furthermore, GC content, mappability, and fragment length introduce biases into the observed contact frequencies [24], while sequencing depth limits the amount of contact information recovered in Hi-C experiments [25]. Although individual steps of the contact-detection process have been investigated, for example through direct measurements of ligation frequencies in 3C [23], their combined effect on the probability of recovering a spatial contact remains poorly quantified.

Previous studies have approached this problem by characterizing single-cell Hi-C efficiency relative to the theoretical maximum number of ligation products. For example, Ulianov et al. [26] reported 33,291 unique contacts per *Drosophila* nucleus, corresponding to approximately 5% of this theoretical maximum, with similarly low fractions reported in the first single-cell Hi-C study [1]. However, the number of theoretically possible ligation products is not necessarily equal to the number of spatial contacts that exist in a given cell. Recent studies have addressed a complementary problem by calibrating population-level chromatin interaction frequencies against independent imaging measurements. Li et al. compared Hi-C signals with absolute frequencies of engineered chromosomal contacts measured by time-lapse fluorescence microscopy of rapamycin-inducible LacO/TetO-tagged loci in yeast, whereas Jusuf et al. calibrated Micro-C loop intensities in mouse embryonic stem cells against absolute looping probabilities inferred from live-cell imaging of the *Fbn2*, *Npr3*, and synTAD loci [27, 28]. These approaches convert relative contact-map intensities into population-level interaction probabilities rather than quantifying the fraction of existing spatial contacts recovered in individual cells.

To estimate this fraction, one needs an independent spatial reference and a definition of spatial proximity. However, even when such a reference is available, the unknown spatial range of contact detection introduces a fundamental ambiguity. The same fraction of observed contacts can result from a small capture radius combined with a high recovery probability or a larger capture radius combined with a lower recovery probability. Thus, the observed contact frequency reflects both the probability of sufficient spatial proximity between two chromatin loci and the efficiency of contact detection [13, 29]. Existing quantitative approaches have largely focused on characterizing the spatial component of contact detection [16–18, 30, 31]. To disentangle these two contributions, an additional statistical observable is needed that responds differently to the spatial range and completeness of contact detection.

Such complementary information can be obtained from higher-order contact statistics. Unlike conventional bulk Hi-C, multiplexed FISH preserves information about the simultaneous spatial positions of multiple genomic loci within individual chromatin conformations, allowing direct assessment of multi-way contacts. Bintu et al. [2] demonstrated widespread cooperativity among contacts between 30-kb chromatin segments, which persisted after cohesin depletion. Zhao et al. [32] characterized promoter–enhancer hubs at the *SOX9* and *MYC* oncogenic loci by assessing simultaneous contacts between regulatory elements in individual alleles. Recent developments in combinatorial labeling and live-cell imaging have further extended the possibilities for studying multi-way chromatin interactions [33–35]. Complementary information can be obtained from dedicated multi-contact ligation assays and computational approaches [36–38]. In particular, Tavares-Cadete et al. [39] interpreted strings of successive contacts detected by multi-contact 3C (MC-3C) as percolation paths through three-dimensional chromatin networks. By analyzing the statistics of these paths in combination with polymer simulations, they found that interacting chromosomes and chromosomal domains are largely topologically disentangled during interphase. Hildebrand et al. [40] subsequently employed this approach to characterize chromosome disentanglement during mitotic exit, revealing its dependence on topoisomerase II activity.

Importantly, correlations between spatial contacts need not originate from specific cooperative interactions but can arise from polymer geometry and connectivity alone [37, 38, 41]. Analytical studies of fractal polymers have demonstrated that many-body contact probabilities generally cannot be reduced to independent single-loop contributions [41]. Recent theoretical work by Vergazov, Palyulin, and Polovnikov [42] demonstrated that such geometrical correlations promote the formation of closed contact cycles, thereby reducing the global connectivity of polymer contact networks relative to networks with independently formed contacts and identical genomic contact-length distributions. In particular, the conditional probability of closing a contact triangle remains finite even in the limit of vanishing contact density. Interestingly, the effect of spatial contact correlations on network connectivity was found to be considerably weaker in experimental single-cell Hi-C networks than in spatial polymer models, potentially reflecting incomplete contact recovery. These observations suggest that higher-order contact statistics encode information not only about the spatial organization of chromatin but also about the process through which spatial contacts are experimentally recorded. Contact transitivity provides a natural measure of such correlations at the level of three genomic loci.

Here, we explore how contact transitivity, a statistical measure of how often two loci in contact with a third locus are also in contact with each other, can be used to characterize both chromatin organization and the process of contact detection. We first derive the scale dependence of contact transitivity for an ideal Gaussian polymer and show that the pairwise and three-locus contact statistics of experimental chromatin traces are consistent with a common effective polymer length scale. We then demonstrate that the joint analysis of these two observables enables quantitative characterization of incomplete contact detection in single-cell Hi-C. Under homogeneous and independent contact recovery, the pair-contact fraction and transitivity depend differently on the capture radius but both scale linearly with the recovery probability. This property allows us to jointly infer the effective capture radius and the probability of recovering a spatial contact by combining contact statistics from multiplexed FISH and single-cell Hi-C data (Fig. 1).

**Fig 1.**
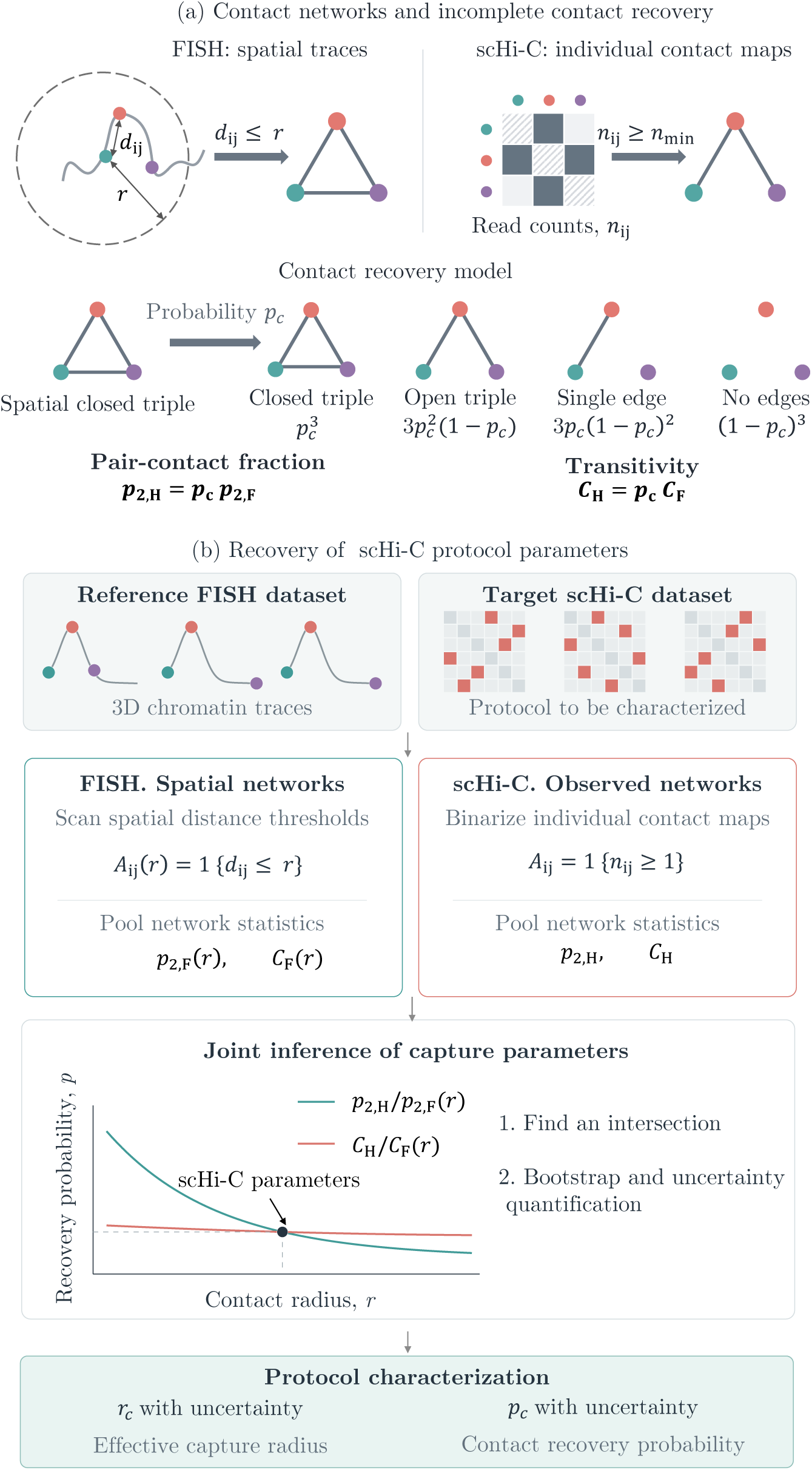
Overview of contact-network construction and capture-parameter inference. (a) Spatial imaging yields locus coordinates and a distance-threshold graph; scHi-C yields a graph after binning and thresholding contact counts. Independent recovery of the three edges of a spatial triangle gives probabilities *p_c_*^3^, 3*p_c_*^2^(1 *− p_c_*), 3*p_c_*(1 *− p_c_*)^2^ and (1 *− p_c_*)^3^ for recovering three, two, one or zero edges, respectively. (b) Spatial and observed contact-network statistics provide two candidate recovery-probability curves. Their unique physically admissible intersection, when present, identifies the effective capture radius and recovery probability.

Although motivated by polymer geometry, the proposed method does not require an explicit polymer model of chromatin organization. We evaluate its accuracy using synthetic contact networks, compare it with alternative estimators, and assess its sensitivity to experimental uncertainties. Using a common spatial reference for the *HoxA* region from Murphy et al. [43] at a genomic resolution of 5 kb, we obtain contact recovery probabilities ranging from approximately 7% to 28% for three mouse embryonic stem cell scHi-C datasets, suggesting that the vast majority of spatial contacts remain undetected in Hi-C experiments. Notably, two datasets with nearly identical effective capture radii (approximately 70 nm) exhibit a twofold difference in contact recovery probability. These findings highlight the distinction between the spatial resolution and completeness of contact detection in Hi-C and demonstrate how higher-order contact statistics can be used not only to characterize chromosome organization but also to quantify how faithfully experimental methods capture it.

## Results

### Polymer connectivity increases contact transitivity above the random geometric limit

Even in the absence of specific interactions between genomic loci, spatial contacts are not statistically independent. If two loci are in contact with a third locus, their positions are constrained to the same spatial neighborhood, increasing the probability that they are also in contact with each other. Contact transitivity provides a quantitative measure of such three-locus correlations. Recently, Vergazov, Palyulin, and Polovnikov [42] demonstrated that spatial constraints give rise to a finite probability of triangle closure even in the limit of vanishing contact density, with important consequences for the connectivity of polymer contact networks. Here, we investigate how contact transitivity depends on the spatial scale at which contacts are defined, distinguishing the contributions of local geometry, polymer connectivity, and finite chain size.

As a reference system, we consider an ideal Gaussian chain, which lacks specific interactions, excluded-volume effects, and active mechanisms of chromatin organization [44]. This allows us to isolate the contribution of polymer connectivity to three-locus contact statistics. We analytically identify three limiting regimes of contact transitivity, determined by the relationship between the contact radius *r*, the root-mean-square bond length *b*, and the radius of gyration *R_g_* (Fig. 2a):

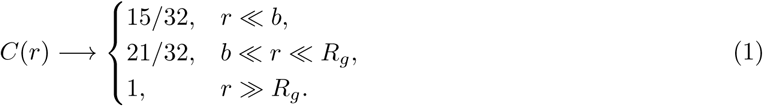

**Fig 2.**
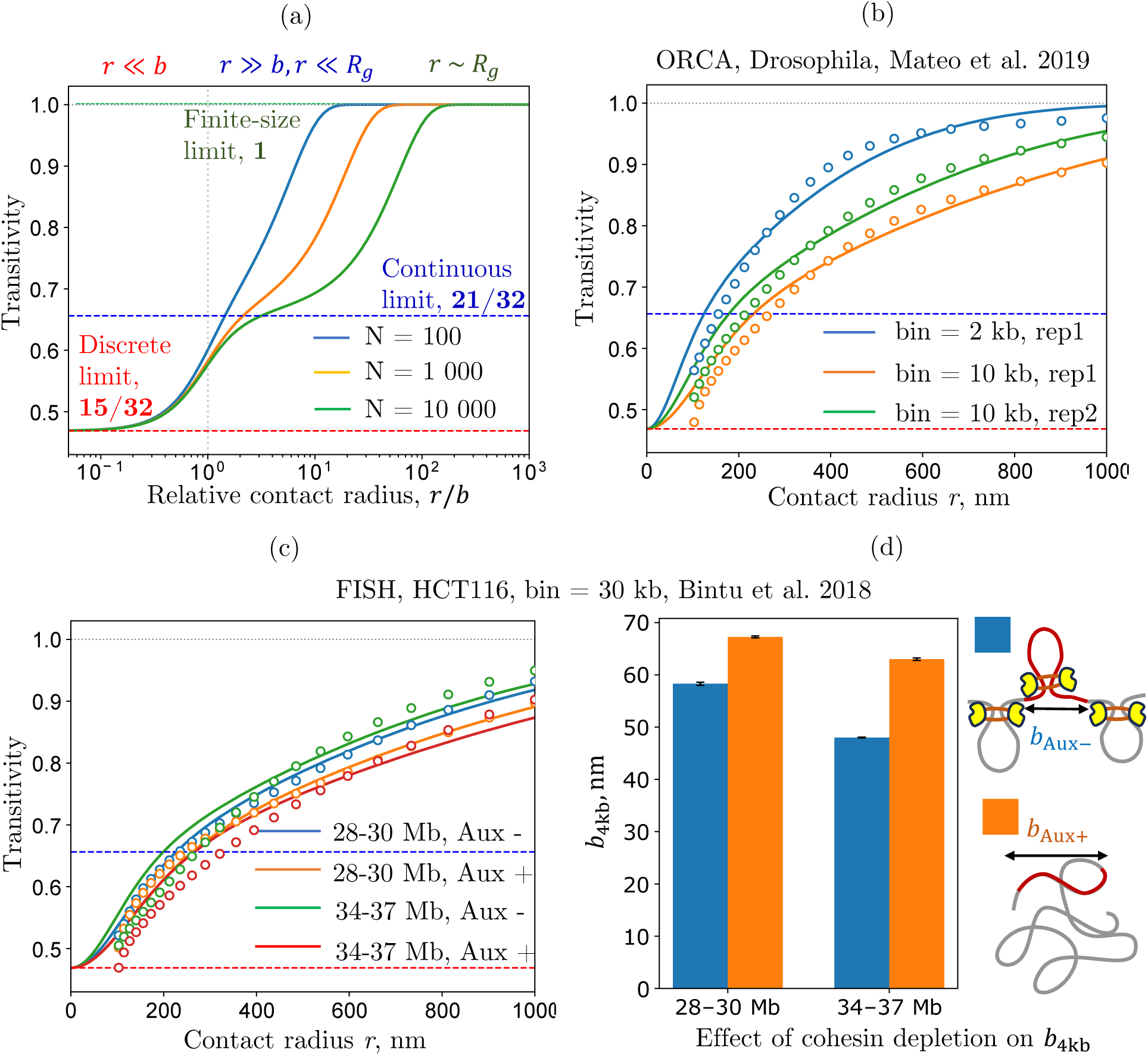
Gaussian-chain reference and effective chromatin dimensions. (a) Theoretical transitivity as a function of *r/b* for chains of different lengths. Horizontal guides mark the discrete (15*/*32), continuous-chain (21*/*32) and complete-graph (1) limits. (b,c) Experimental mean transitivity in representative ORCA [3] and HCT116 [2] traces, compared with Gaussian-chain reference curves. Markers show experimental mean transitivity, and solid lines show the fitted Gaussian-chain reference curves. (d) Effective bond lengths in HCT116 cells before and after cohesin depletion [2], obtained from chromatin traces at 30-kb resolution and rescaled to a common genomic sampling step of 4 kb using Eq. (21), and a schematic illustration of how loop extrusion affects spatial distances between genomic loci. Error bars indicate bootstrap standard deviations. Fit parameters are listed in Supplementary Table S4.

At contact radii much smaller than the bond length, the joint probability density of the two relative displacement vectors defining a connected triple is approximately uniform within the contact domain. The probability of closing the triple is therefore determined solely by the geometry of the contact spheres and is insensitive to the underlying polymer connectivity. In this limit, we recover the transitivity of a three-dimensional random geometric graph, 15*/*32 ≃ 0.469 [45], as previously derived for spatial polymer networks of arbitrary fractal dimension in [42].

At intermediate scales, where the contact radius exceeds the bond length but remains small compared with the overall polymer size, polymer connectivity becomes essential. In this regime, the chain can be treated as effectively continuous, and the contour-integrated Gaussian propagator decays inversely with spatial distance. Consequently, the spatial density of monomers around a given monomer is no longer approximately uniform but increases towards the central monomer. This spatial inhomogeneity, together with the correlations between the positions of monomers imposed by chain connectivity, favors the formation of closed triples. Integration over the corresponding contact domains yields a scale-independent transitivity of 21*/*32 ≃ 0.656 (see Supplementary Section 1.5.2). Thus, even in the absence of specific interactions, polymer connectivity increases contact transitivity by 40% relative to the random geometric limit.

Finally, when the contact radius substantially exceeds the spatial extent of the polymer, nearly all monomer pairs are in contact. The contact network approaches a complete graph, and its transitivity approaches unity.

The emergence of three distinct regimes requires a sufficiently long polymer chain, such that the bond length and the radius of gyration are well separated. For shorter chains, characteristic of many chromatin-tracing experiments, the crossovers between the three regimes overlap, and a distinct intermediate plateau may no longer be resolved (Fig. 2a).

To characterize the full dependence of transitivity on the contact radius, including the crossovers between the limiting regimes, we developed a semi-analytical approach based on the calculation of open- and closed-triple probabilities for Gaussian chains of finite length. This approach yields the contact statistics without explicitly sampling polymer conformations. The theoretical predictions show excellent agreement with independent Monte Carlo simulations for chains of different lengths, reproducing the pair-contact fraction, the numbers of open and closed triples, and the resulting transitivity (Supplementary Fig. S1).

Taken together, these results establish a scale-dependent geometrical reference for interpreting three-locus chromatin contacts. In particular, they demonstrate that substantial variations in contact transitivity can arise from polymer connectivity and finite chain size alone, without invoking specific interactions between genomic loci.

### Pairwise and three-locus chromatin contact statistics reveal a common effective polymer length scale

We next investigated whether the theoretical predictions derived for an ideal Gaussian polymer can describe the contact statistics of experimentally observed chromatin conformations. To compare the polymer model with multiplexed FISH data, each traced genomic locus was represented as a monomer of an effective polymer chain. The number of monomers was therefore determined by the genomic extent of the traced region and the genomic sampling step. The only adjustable spatial parameter of the model was the effective root-mean-square bond length *b*, which determines the characteristic spatial separation between consecutive sampled loci.

Despite the simplicity of the model, the theoretical transitivity curves closely reproduce the experimental dependencies observed across different genomic regions, cell lines, and organisms (Fig. 2b,c; Supplementary Fig. S2). The root-mean-square errors of the mean-transitivity fits range from 0.006 to 0.029 (Supplementary Table S4). At small contact radii, however, experimental transitivity is systematically lower than the analytical prediction.

A more stringent test of the effective Gaussian description is whether different contact observables can be characterized by the same spatial scale. We therefore estimated the effective bond length from the pair-contact fraction in addition to transitivity, using the analytical expression in Eq. (20) for the Gaussian polymer.

Both pairwise and three-locus contact statistics yield similar estimates of the effective bond length. The ratio of the bond length obtained from triples, *b*_3_, to that obtained from pairs, *b*_2_, ranges from 0.87 to 1.23, with the two estimates differing by less than 20% relative to *b*_2_ in 10 of the 11 analyzed datasets. The overall agreement between the two estimates indicates that the integrated pairwise and three-locus contact statistics of chromatin can be described approximately by a common effective spatial scale.

This effective scale can be used to quantify changes in chromatin organization under different biological conditions. We tested this possibility using chromatin-tracing data obtained in HCT116 cells before and after auxin-induced cohesin depletion. In both analyzed genomic regions, cohesin depletion shifts the pair-contact and transitivity curves towards larger spatial scales (Fig. 2). Despite this shift, however, the qualitative behavior of transitivity remains unchanged upon cohesin depletion.

For the 28–30 Mb genomic region, the effective bond length rescaled to a common genomic sampling step of 4 kb increases from 58.3 to 67.2 nm, corresponding to an increase of approximately 15%. For the 34–37 Mb region, the corresponding increase is from 48.0 to 63.0 nm, or approximately 31%. Importantly, an increase in the effective bond length is observed when fitting either the pair-contact fraction or transitivity (Supplementary Table S4).

These results are consistent with previously reported chromatin decompaction following cohesin depletion [46–48]. In the presence of active loop extrusion, part of the polymer contour is incorporated into loops, which can reduce characteristic spatial distances between loci at a fixed genomic separation [49–51]. Thus, changes in chromatin organization associated with cohesin depletion can be quantified at the level of integrated contact statistics through changes in a single effective spatial parameter, even without explicitly incorporating loop extrusion into the polymer model.

Taken together, these results demonstrate that pairwise and three-locus contact statistics provide consistent quantitative information about the spatial organization of chromatin. So far, however, we have considered spatial contact networks constructed directly from measured locus coordinates. In ligation-based experiments, the observed contact networks reflect both the spatial organization of chromatin and incomplete contact detection. We therefore examine whether the joint analysis of these two observables can separate these contributions.

### Contact transitivity enables joint inference of capture radius and recovery probability in single-cell Hi-C

While previous studies have largely focused on estimating the spatial range of contact detection (Supplementary Table S5), our objective is to quantify the probability of recovering spatial contacts. Because this probability depends on the operational definition of spatial proximity, the capture radius must also be inferred.

Here, we adopt a simple hard-cutoff kernel that allows us to separate the spatial range of contact detection from its efficiency:

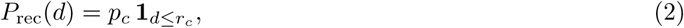

where *r_c_* is the effective capture radius and *p_c_* is the contact recovery probability. Within this model, each contact between loci separated by no more than *r_c_* is recovered independently with probability *p_c_*. The sensitivity of the inferred parameters to the choice of capture kernel is assessed below.

The overall fraction of observed pairwise contacts alone is insufficient to identify both parameters. Indeed, the same observed contact fraction can result from either a small capture radius combined with a high recovery probability or a larger capture radius combined with a lower recovery probability.

An additional constraint can be obtained from three-locus contact statistics. Under independent contact recovery, all three edges of a spatial triangle are recovered with probability 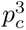, whereas two specified edges sharing a common vertex are recovered with probability 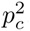. Consequently, the expected numbers of closed triples and connected triples scale as 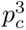 and 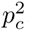, respectively (Fig. 1a).

At the ensemble level, the pair-contact fraction and pooled transitivity therefore satisfy

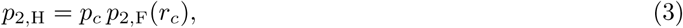

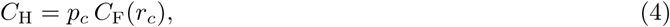

where the subscripts H and F denote the scHi-C and FISH contact-network statistics, respectively. Thus, despite the different scaling of pairwise contacts and closed triples with the recovery probability, both the pair-contact fraction and pooled transitivity scale linearly with *p_c_*. Their ratio is consequently invariant under homogeneous independent contact recovery:

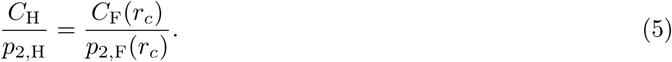

This relationship provides a geometrical constraint on the effective capture radius that is independent of the unknown contact recovery probability. Using experimental FISH traces as an independent spatial reference, we can therefore determine *r_c_*, provided that a unique physically admissible solution exists, and subsequently obtain the contact recovery probability:

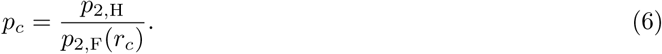

Equivalently, both parameters can be inferred by constructing two candidate recovery-probability curves as functions of the assumed capture radius:

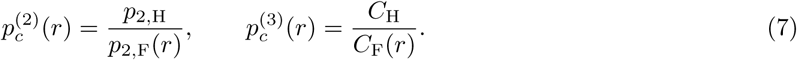

A unique physically admissible intersection of these curves identifies the effective capture radius and contact recovery probability (Fig. 1b).

Importantly, the dependence of the pair-contact fraction and pooled transitivity on the contact radius can be obtained directly from experimental spatial traces. The joint analysis of these two observables therefore enables quantitative estimation of contact recovery efficiency relative to an independently calibrated spatial criterion of proximity, without requiring an explicit model of chromatin organization.

### Contact transitivity reduces model-dependent bias in capture-parameter inference

Although the proposed approach does not require explicit assumptions about polymer statistics, it relies on an approximate description of the contact-detection kernel. We therefore first investigated the sensitivity of the inferred parameters to the use of a hard spatial cutoff instead of a smoothly varying contact recovery probability. To this end, we generated synthetic contact networks from ideal Gaussian-chain conformations using different capture radii and recovery probabilities and two types of capture kernels: a hard cutoff and a Gaussian kernel. In both cases, parameter inference was performed assuming a hard-cutoff kernel.

When the same kernel was used for data generation and inference, a unique physically admissible solution was obtained in 95.3% of simulations. Among successful inversions, the median absolute relative errors in the inferred capture radius and recovery probability were 1.7% and 3.3%, respectively. When a Gaussian kernel was used to generate contacts, the corresponding median absolute relative deviations increased to 10.2% and 10.0%, relative to the characteristic Gaussian width and the mean recovery probability within this width, respectively. The fraction of successful inversions decreased to 88.0% (Supplementary Fig. S7). Thus, within the investigated parameter range, the hard-cutoff approximation provides relatively robust estimates of effective capture parameters, even when the underlying recovery probability decreases smoothly with spatial distance.

To further assess the advantages and limitations of the proposed approach, we compared it with alternative methods for capture-parameter inference (Table 1). An important distinction between these methods is whether they retain information about the absolute amplitude of contact probabilities. Within a model with a homogeneous contact recovery probability,

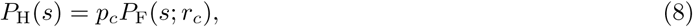

**Table 1.** Comparison of approaches to capture-parameter inference.

| **Method** | **Observable** | *r<sub>c</sub>* | *p<sub>c</sub>* | **Explicit poly-mer model** | **Main limitation** |
|---|---|---|---|---|---|
| Correlation maximiza-tion [14, 15] | Correlation between FISH and Hi-C con-tact maps | Yes | No | No | Weak sensitivity to the spatial thresh-old near the correlation maximum |
| Direct *P*(*s*) fitting (see [16]) | Absolute genomic-distance-dependent contact probability | Yes | Yes | Gaussian chain | Sensitivity to local polymer statistics and parameter identifiability |
| Polovnikov and Starkov [17] | Logarithmic deriva-tive of *P*(*s*) | Yes | No | Polymer with loop extrusion | Requires sufficient data to resolve the minimum in the logarithmic deriva-tive |
| **Pairs–triples (this work)** | Pair-contact frac-tion and pooled transitivity | Yes | Yes | No | Requires a comparable spatial refer-ence and sufficient closed-triple statis-tics |

The optimal spatial threshold obtained by correlation maximization, the Gaussian capture width inferred by the dip-based method, and the hard-cutoff radius represent different definitions of the characteristic spatial scale of contact detection. Recovery of *p<sub>c</sub>* by direct *P*(*s*) fitting requires absolute contact probabilities and sufficient information to identify both parameters.

and therefore

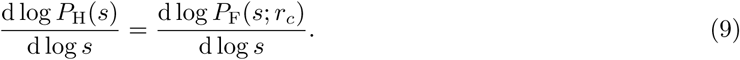

Similarly, the Pearson correlation coefficient is invariant under multiplication of contact frequencies by a positive constant. Consequently, approaches based on either the logarithmic derivative of *P* (*s*) or correlation maximization between contact maps cannot independently determine *p_c_*.

Direct fitting of absolute contact probabilities is thus the only alternative method considered here that can address the same two-parameter inverse problem as the proposed approach. For an ideal Gaussian polymer, the distribution of spatial distances between loci is known analytically, allowing both capture parameters to be inferred by fitting the experimental *P* (*s*) dependence (see Methods and [16]). Given the close agreement between integrated chromatin contact statistics and Gaussian polymer predictions demonstrated above, one might expect the two approaches to yield comparable estimates of the capture parameters.

To test this expectation, we compared capture-parameter estimators using synthetic contact networks generated from both ideal Gaussian-chain conformations and experimentally measured chromatin conformations from *Drosophila* and mouse embryonic stem cells (mESCs). In all cases, synthetic contacts were generated using a hard-cutoff kernel with a capture radius of 150 nm and a recovery probability of 0.1 (Supplementary Fig. S8).

For ideal Gaussian polymers, all three applicable estimators accurately recovered the input capture radius. At the largest analyzed sample size, the inferred radii were approximately 150–152 nm, while the recovery probabilities inferred by the two applicable estimators differed from the input value by less than 2% (Supplementary Fig. S8a,b).

However, the agreement between the estimators breaks down when experimentally measured chromatin conformations are used. Direct fitting of *P* (*s*) based on the Gaussian polymer model systematically overestimated the capture radius and underestimated the contact recovery probability. For synthetic datasets comprising 1,000 scHi-C cells, the median inferred radii were 475 and 379 nm for *Drosophila* and mESCs, respectively, with corresponding recovery probabilities of 0.012 and 0.037. In contrast, the joint analysis of pairwise and three-locus contact statistics recovered capture radii of 145 and 150 nm and recovery probabilities of 0.096 and 0.101, respectively (Supplementary Fig. S8c–f). These differences persisted as the number of synthetic scHi-C cells increased, indicating that the discrepancy reflects a systematic bias rather than insufficient sampling alone.

Correlation maximization yielded median spatial thresholds close to the generating capture radius: 160 nm for *Drosophila* and 150 nm for mESCs. However, the correlation exhibited a broad maximum as a function of the spatial threshold. The median widths of the corresponding near-optimal intervals were 80 and 50 nm, respectively.

The poor performance of *P* (*s*) fitting based on the Gaussian polymer model is particularly remarkable given the close agreement between integrated experimental contact statistics and Gaussian polymer predictions. To investigate the origin of this discrepancy, we examined the distributions of spatial distances between loci at fixed genomic separations. For both *Drosophila* and mESC chromatin, the experimental distributions exhibited substantial scale-dependent deviations from Gaussian statistics (Supplementary Fig. S4). In particular, the fraction of spatially proximal locus pairs could be either higher or lower than predicted by the Gaussian model, depending on the genomic separation.

These deviations affect integrated and genomic-distance-dependent contact statistics differently. When integrated contact-network statistics are calculated, contributions from pairs and triples of loci at different genomic separations are combined, allowing deviations from Gaussian statistics at individual genomic scales to partially cancel out. In contrast, capture-parameter inference from *P* (*s*) is particularly sensitive to polymer statistics at short genomic separations. Indeed, in the small-capture-radius limit, the Gaussian polymer model predicts

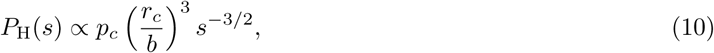

where *s* is expressed in genomic sampling steps. In this regime, changes in the capture radius can be compensated by changes in the recovery probability. Separate identification of the two parameters therefore relies primarily on deviations from this asymptotic scaling at short genomic separations. Even relatively small discrepancies between the assumed and actual polymer statistics in this range can consequently lead to substantial errors in the inferred capture parameters.

One possible source of deviations from free Gaussian chain statistics is active loop extrusion. As demonstrated above, cohesin depletion substantially changes the effective spatial dimensions of chromatin (Fig. 2). However, the effect of loop extrusion need not be restricted to a rescaling of the effective bond length. At a fixed genomic separation, the distribution of spatial distances between two loci also depends on the configuration of extruded loops. Averaging over different loop configurations can therefore generate non-Gaussian distance distributions even when the underlying polymer segments follow Gaussian statistics. Indeed, analytical studies of polymers with random loops have demonstrated that loop disorder breaks the conventional Gaussian relationship between spatial distances and contact probabilities [49–51].

To investigate whether explicitly accounting for loop extrusion improves capture-radius inference, we also considered the method developed by Polovnikov and Starkov [17]. This approach incorporates loop extrusion into an analytical polymer model and infers the characteristic capture radius from the minimum in the logarithmic derivative of *P* (*s*). For synthetic contact networks generated from mESC chromatin conformations, this method, when yielding a physically admissible solution, produced estimates of the characteristic capture length that were substantially closer in magnitude to the input spatial scale than those obtained by fitting *P* (*s*) with a free Gaussian chain. The radii are compared using their original kernel definitions. For synthetic contact networks generated from *Drosophila* chromatin conformations, however, no admissible estimates were obtained using this method (Supplementary Fig. S8). These observations are consistent with the possibility that loop extrusion contributes to local deviations from free Gaussian chain statistics, although differences in the capture kernels and inference procedures prevent attributing the improvement exclusively to the inclusion of loop extrusion.

Taken together, our numerical experiments demonstrate that agreement between integrated chromatin contact statistics and Gaussian polymer predictions does not guarantee accurate capture-parameter inference based on an explicit Gaussian polymer model. Using empirical spatial contact statistics as a reference avoids this source of systematic error and enables joint inference of both capture parameters.

### Single-cell Hi-C datasets exhibit substantial differences in spatial contact recovery efficiency

We applied the proposed approach to experimental single-cell Hi-C and chromatin-tracing datasets from *Drosophila* and mouse embryonic stem cells (mESCs). For each combination of a spatial reference and a scHi-C dataset, we inferred the effective capture radius *r_c_* and the contact recovery probability *p_c_*. The 95% bootstrap confidence intervals were defined by the 2.5th and 97.5th percentiles of the accepted bootstrap estimates.

For mESCs, we compared three scHi-C datasets at a common genomic resolution of 5 kb using the pooled spatial reference for the *HoxA* region from Murphy et al. (Fig. 3b). To maintain a comparable definition of an edge across the analyzed datasets, we considered only directly ligated fragment pairs in scNanoHi-C, since decomposing concatemers into all possible pairs would introduce indirect contacts and alter both pairwise and three-locus contact statistics.

**Fig 3.**
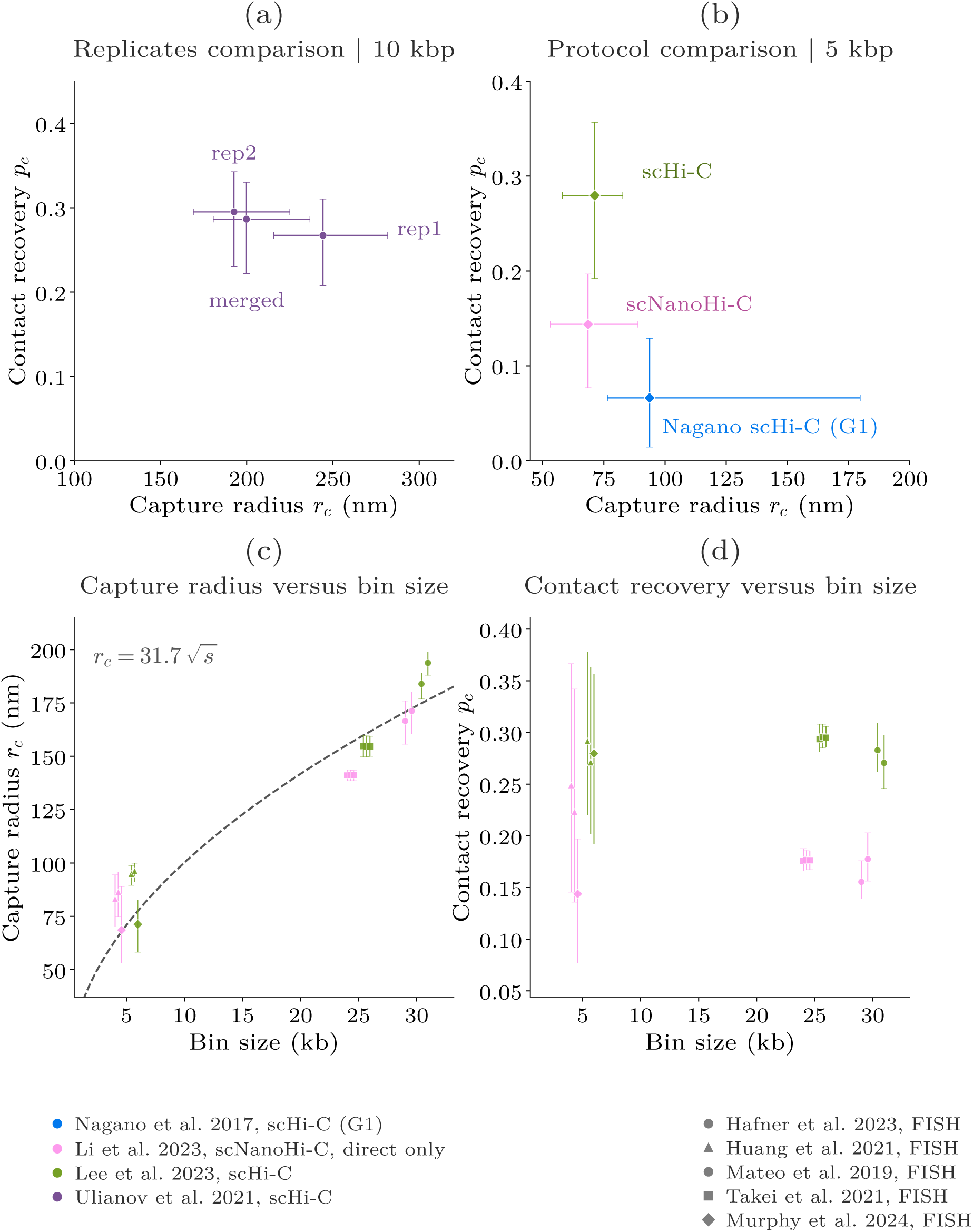
Capture parameters inferred from experimental contact networks. Marker shapes identify the spatial references, and colors identify the Hi-C datasets. (a) Estimates for two 10-kb *Drosophila* ORCA replicates and their combined spatial reference, compared with the same snHi-C dataset. (b) Comparison of three mESC single-cell Hi-C datasets using the same 5-kb spatial reference. (c,d) Inferred capture radius and contact recovery probability across genomic bin sizes for two mESC protocols. Error bars indicate conditional 95% bootstrap percentile intervals.

The inferred contact recovery probabilities differed substantially across datasets, ranging from approximately 7% to 28%. For the dataset G1 cells of Nagano et al. [52], the effective capture radius was approximately 94 nm, with a contact recovery probability of approximately 7%. For scNanoHi-C [53], the corresponding values were 69 nm and 14%, whereas the dataset of Lee et al. [54] yielded approximately 71 nm and 28%. Notably, despite their nearly identical effective capture radii, the datasets of Li et al. and Lee et al. exhibit a twofold difference in contact recovery probability. These results demonstrate that the spatial specificity of contact detection and the completeness of contact recovery represent distinct characteristics of scHi-C datasets. Estimation of the capture radius alone is therefore insufficient to characterize contact recovery efficiency.

For *Drosophila*, we additionally investigated the sensitivity of the inferred parameters to the choice of spatial reference. Two independent ORCA datasets at 10-kb resolution [3] were compared with the same snHi-C dataset [26] (Fig. 3a). The inferred capture radii were 244.2 and 192.6 nm, with corresponding recovery probabilities of 26.7 and 29.5%, respectively. Combining the two spatial references yielded *r_c_*= 199.8 nm and *p_c_* = 28.6%. Despite the differences in inferred capture radii, the contact recovery probabilities obtained using the two spatial references were similar. This indicates internal consistency of the estimates with respect to the choice of spatial reference. However, the ORCA traces were obtained from *Drosophila* embryos, whereas the snHi-C data were obtained from BG3 cells. The agreement between the two estimates therefore does not constitute independent validation of the absolute recovery probability, which should be interpreted in light of the differences between the analyzed cell populations.

To further assess the characteristic spatial scale of contact detection in mouse cells, we compared our estimates with those obtained using alternative capture-radius estimators (Fig. 4). Using three mESC spatial references at 5-kb resolution and the same scHi-C dataset of Lee et al. [54], the proposed method yielded capture radii ranging from 71.3 to 96.3 nm. Correlation maximization between FISH-derived proximity maps and Hi-C contact maps yielded a substantially broader range of estimates, from 70 to 220 nm. These observations are consistent with our numerical experiments, which demonstrated that the correlation is relatively insensitive to variations in the spatial threshold near its optimum. For the proposed method, uncertainty in the estimates was additionally quantified using whole-trace and whole-cell bootstrap resampling (Fig. 4). We further compared our estimates with the characteristic Gaussian capture widths obtained using the method of Polovnikov and Starkov [17], based on the minimum (dip) in the logarithmic derivative of *P* (*s*). This method yielded widths of 89.2 and 106.5 nm for mESC bulk Hi-C and pooled scHi-C from mouse neural progenitor cells, respectively.

**Fig 4.**
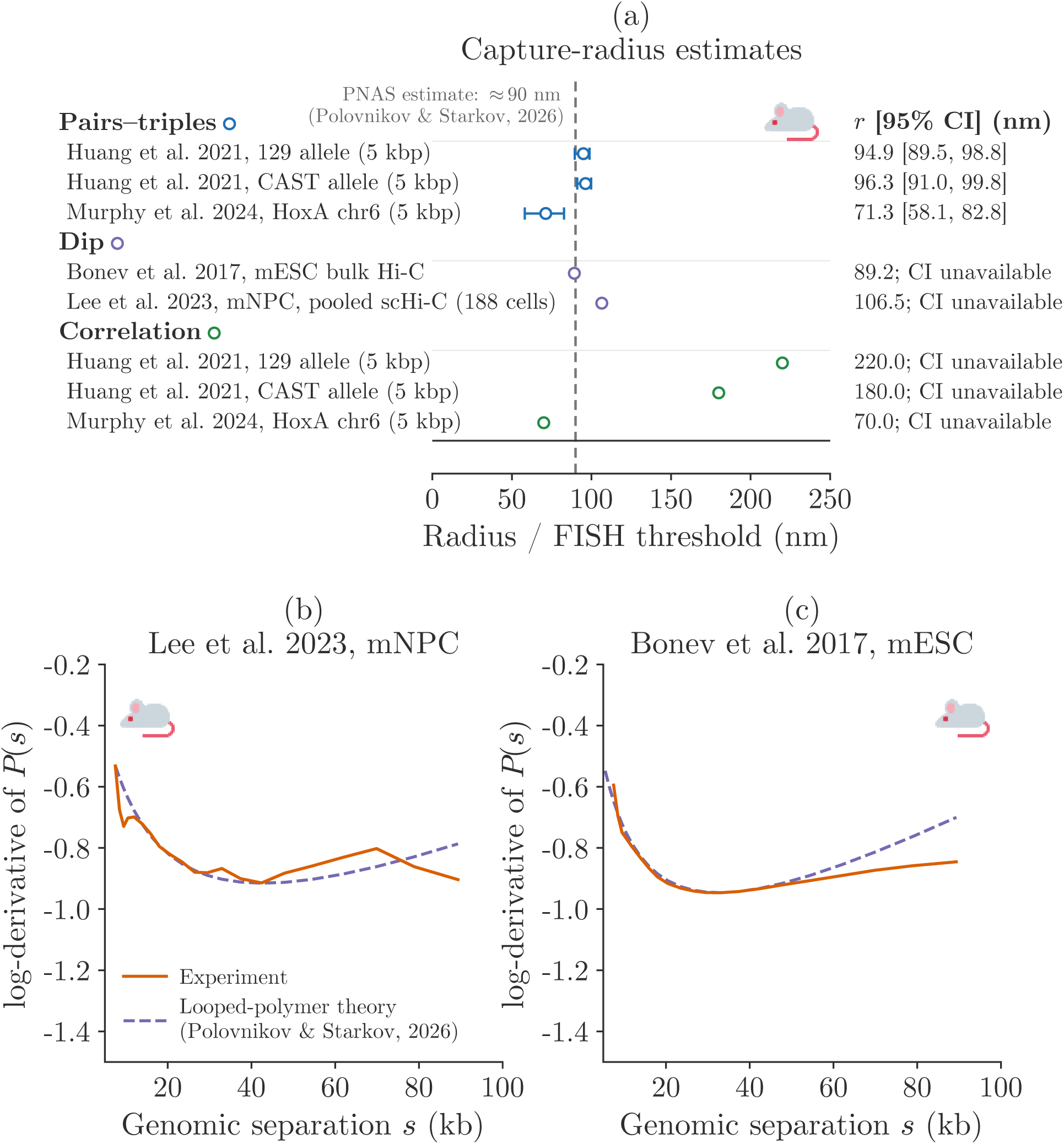
(a) Comparison of capture-radius estimates for mouse datasets. The pair–triple estimator and correlation maximization use three 5-kb FISH references and the same 94-cell mESC scHi-C dataset [54]. The former uses statistics of individual contact graphs pooled across cells, whereas the latter uses a pooled contact map. The dashed vertical line indicates the average Gaussian capture width of approximately 90 nm reported by Polovnikov and Starkov [17]. Blue markers indicate pair–triple point estimates, with error bars showing conditional 95% bootstrap percentile intervals. Green markers denote correlation optima, and purple markers denote dip estimates from mESC bulk Hi-C [55] and pooled scHi-C from 188 mouse neural progenitor cells [54]; confidence intervals are unavailable for these estimates. Dip estimates retain their Gaussian-kernel definition. (b,c) Logarithmic derivatives of *P* (*s*) for pooled scHi-C from mouse neural progenitor cells and mESC bulk Hi-C, respectively, together with the fitted loop-extrusion model [17].

Despite differences in the analyzed datasets, cell populations, and capture-kernel definitions, these estimates are comparable in magnitude to both our inferred capture radii and the average Gaussian capture width of approximately 90 nm reported by Polovnikov and Starkov across mammalian datasets. The key advantage of our approach is that it characterizes not only the spatial selectivity of contact detection but also its completeness, thereby providing a more comprehensive description of the contact-detection process.

### Genomic resolution and sequencing depth differentially affect contact capture parameters

Published estimates of the characteristic spatial scale of contact detection in Hi-C range from tens to several hundred nanometers (Supplementary Table S5). One potential source of this variation is the genomic resolution at which Hi-C and spatial imaging data are compared. A contact between two genomic bins may originate from the proximity of individual fragments within these bins, whereas chromatin imaging represents each bin by a single effective spatial position. The inferred capture radius may therefore depend on the genomic bin size. To investigate this possibility, we compared capture parameters inferred for two scHi-C protocols using spatial references with different genomic sampling resolutions (Fig. 3c,d).

For both protocols, larger genomic bins were systematically associated with larger effective capture radii. The inferred radii were approximately 65–100 nm at 5-kb resolution, 140–160 nm at 25-kb resolution, and 165–195 nm at 30-kb resolution. Despite differences in experimental protocols and spatial references, the inferred capture radii were consistent with a square-root dependence on genomic bin size:

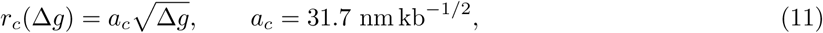

where Δ*g* is the genomic bin size (Fig. 3c). This dependence is consistent with the scaling of the spatial dimensions of a Gaussian polymer segment, suggesting that the effective capture radius partly reflects the spatial extent of the genomic regions represented by individual bins [17]. In contrast, no similarly consistent dependence on genomic bin size was observed for the contact recovery probability (Fig. 3d).

Beyond genomic resolution, the inferred capture parameters may be affected by experimental uncertainties and the amount of available data in both spatial imaging and single-cell Hi-C (Supplementary Figs. S9 and S10). For the spatial reference, we considered three sources of uncertainty: localization error, a limited number of spatial traces, and incomplete detection of genomic loci. Added localization noise systematically increased the inferred capture radius, whereas the contact recovery probability was less sensitive to this perturbation. For the tested experimental spatial traces and a reference capture radius of 300 nm, a mean localization displacement of 100 nm increased the inferred radius by approximately 7% (Supplementary Fig. S10a,b). Unlike localization noise, which directly perturbs spatial distances, random omission of loci primarily reduces the amount of available contact information. Accordingly, random removal of up to 80% of loci produced little systematic change in either inferred parameter among successful inversions. Reducing the number of spatial traces also had a relatively small effect on the parameter estimates over the investigated range (Supplementary Fig. S10c,d,i,j).

For scHi-C data, we distinguished between the number of sampled cells and the number of retained read pairs. These two quantities affect contact statistics in fundamentally different ways: the former determines how many chromatin conformations are sampled, whereas the latter determines how extensively contacts within these conformations are recovered. Reducing the number of sampled cells primarily increased the statistical uncertainty of the inferred parameters. When only 20 cells were retained, the standard deviations of the normalized parameter estimates were approximately 8% for the capture radius and 15–17% for the contact recovery probability (Supplementary Fig. S10e,f). In contrast, reducing the number of retained valid read pairs systematically decreased the inferred contact recovery probability and increased the variability of both parameter estimates, while having a smaller effect on the inferred capture radius (Supplementary Fig. S10g,h).

Taken together, these results support the interpretation of *r_c_* and *p_c_* as distinct characteristics of the contact-detection process. The effective capture radius is primarily associated with the spatial scale at which chromatin contacts are probed, whereas the recovery probability is more sensitive to the extent to which these contacts are experimentally recorded. Importantly, the sensitivity of *p_c_* to read downsampling indicates that it characterizes the overall completeness of contact recovery, encompassing biochemical capture, sequencing, and computational processing, rather than the efficiency of the ligation step alone.

## Discussion

A fundamental challenge in interpreting chromosome conformation capture experiments is to distinguish the rarity of spatial contacts from the inefficiency of their experimental recovery [13, 23]. Previous estimates of scHi-C efficiency have typically been expressed relative to the theoretical maximum number of ligation products [1, 10, 26], while recent calibration approaches have established absolute population-level interaction probabilities [27, 28]. Our approach instead estimates the fraction of existing spatial contacts recovered experimentally, with the spatial criterion of contact determined during inference rather than imposed *a priori*. Importantly, the recovery probability *p_c_* reflects the combined efficiency of biochemical capture, sequencing, and computational processing. The approximately twofold difference in recovery probability between datasets with nearly identical capture radii (Fig. 3b) illustrates why contact density alone is insufficient to characterize the measurement process.

Remarkably, our spatially calibrated recovery probabilities are of the same order of magnitude as the efficiencies reported by Ulianov et al. [26] (5% on average and up to 17% in individual nuclei), despite the fundamentally different definitions and inference principles underlying these estimates. This correspondence is particularly interesting given that our estimates are based exclusively on the spatial contact geometry rather than the theoretical maximum number of ligation products.

The consequences of incomplete contact recovery become particularly pronounced for higher-order contact statistics. Under homogeneous and independent recovery, the probability of fully recovering a spatial contact motif containing *k* edges scales as *p_c_^k^*. Thus, even a pairwise recovery probability of 28% implies that only approximately 2.2% of spatial triangles are fully recovered. The scarcity of closed triples in scHi-C networks should therefore not be interpreted directly as evidence against simultaneous spatial proximity or the existence of multi-way chromatin interactions. Spatially calibrated capture parameters may facilitate the generation of realistic synthetic datasets for benchmarking chromosome reconstruction, contact inference, and network-based identification of chromatin domains [5, 56].

A capture radius is not a molecular ruler. The effective capture radius reflects not only the molecular mechanisms of crosslinking and ligation [17, 20] but also the genomic resolution at which contacts are defined. The observed increase in capture radius with genomic bin size, consistent with square-root scaling (Eq. (11)), suggests that the spatial dimensions of genomic segments contribute to the effective range of contact detection. Similar resolution-dependent increases in spatial contact thresholds have been reported previously [15, 57]. Remarkably, our capture radii inferred at 5-kb resolution are comparable in magnitude to the average Gaussian capture width of approximately 90 nm reported by Polovnikov and Starkov [17] across mammalian Hi-C datasets analysed in 1-kb resolution. This correspondence is particularly striking given the fundamentally different inference principles: while their approach exploits the genomic-distance dependence of Hi-C contact probabilities within a polymer model with loops, ours relies on the joint statistics of pairwise and three-locus contacts calibrated against chromatin imaging data. The convergence of these estimates, despite different capture-kernel and polymer definitions, supports a characteristic spatial scale of contact detection of the order of 100 nm at fine genomic resolution.

Our theoretical results establish a scale-dependent geometrical baseline for interpreting higher-order chromatin contacts. While spatial embedding alone gives rise to a finite probability of triangle closure [41, 42, 45], polymer connectivity further enhances transitivity by 40% in the intermediate continuous-chain regime. Elevated transitivity therefore does not necessarily indicate specific cooperative or multivalent interactions [2, 37, 38]. The approximate agreement between effective polymer length scales inferred independently from pairwise and three-locus contact statistics, together with their sensitivity to cohesin depletion, suggests that integrated contact statistics provide a simple quantitative description of chromatin compaction without explicitly modeling its underlying molecular mechanisms.

The success of an effective Gaussian description of integrated contact statistics does not imply Gaussian conformational statistics at all genomic separations [13, 17, 31, 41]. Local deviations from Gaussian behavior may partially compensate upon integration while producing substantial bias in inverse problems. In particular, the asymptotic contact probability *P* (*s*) of a Gaussian polymer depends on the capture parameters through the combination *p_c_*(*r_c_/b*)^3^, making their separate inference particularly sensitive to polymer statistics at short genomic separations. Polymer models that explicitly account for stochastic loop organization may alleviate this problem [16, 17, 49]. Our approach circumvents this source of bias by using empirical spatial contact statistics rather than assuming a particular model of chromatin folding. More general Gaussian network models can describe polymer conformations with nontrivial fractal scaling [18, 58, 59], providing a natural route for extending the present analytical treatment of contact transitivity beyond ideal chains.

Several limitations remain. First, reliable inference requires comparable ensembles of chromatin conformations in imaging and scHi-C datasets and sufficiently homogeneous and independent contact recovery. Sequence-dependent biases, differences in fragmentation efficiency, and competition between ligation partners may violate these assumptions [20, 24]. Second, localization errors in chromatin imaging may systematically bias the inferred capture radius, particularly when the magnitude of these errors is comparable to the spatial scale of contact detection. The sensitivity of the inferred parameters to the choice of spatial reference, especially for scNanoHi-C, illustrates the importance of these limitations. In this context, the estimates obtained for *Drosophila* should be interpreted with particular caution because the imaging and scHi-C data originate from different cell populations. Finally, the scarcity of closed triples in sparse scHi-C networks imposes an intrinsic statistical limitation on the proposed inference. Under homogeneous and independent contact recovery, the expected number of observed triangles scales as *p_c_*^3^. Consequently, halving *p_c_* requires an eightfold increase in the number of sampled cells to preserve the expected number of observed triangles, all other factors being equal. At low recovery probabilities, triangle detection becomes a rare-event sampling problem [8], leading to large statistical fluctuations and potentially unstable or infeasible parameter inference. The reconstruction of incomplete chromatin distance matrices [56] may extend the applicability of the proposed framework to spatial datasets with substantial locus dropout.

## Methods

### Spatial contact networks and their observables

Consider a spatial configuration of *N* loci with positions **R***_i_*, *i* = 0*, …, N −* 1. Two distinct loci are considered to be in contact if their spatial separation does not exceed a prescribed contact radius *r*.

We distinguish between triangles and connected triples. A triangle is an unordered set of three mutually contacting loci. A connected triple, in contrast, consists of a designated central locus and an unordered pair of its neighbors. It is called closed if the two outer loci are also in contact, and open otherwise (Fig. 1a). The central locus is defined by the contact network rather than by the genomic order of the loci. A set of three loci with exactly two contacts contributes one open triple, since only one of the loci can serve as its center. A triangle contributes three closed triples, since any of its three vertices can be chosen as the central locus. Thus, denoting the number of triangles by *T*, we have *N*_closed_ = 3*T*.

The transitivity also known as the global clustering coefficient of the contact network of configuration *α* is defined as the fraction of connected triples that are closed [60]:

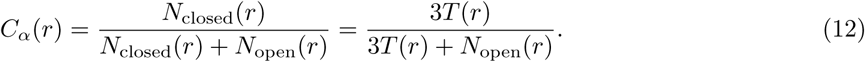

Equivalently, transitivity is the probability that two randomly selected neighbors of a connected triple’s central locus are themselves in contact, when sampling uniformly over all connected triples in the configuration. Configurations containing no connected triples have undefined transitivity; they contribute zero to both pooled triple counts.

Alongside transitivity, for a complete configuration with all pairs eligible, we consider the pair-contact fraction

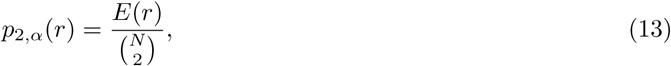

where *E*(*r*) is the number of edges in the contact network. While the pair-contact fraction measures the abundance of pairwise contacts, transitivity characterizes their tendency to form closed triples.

For an ensemble of configurations, we pool the contact counts before computing the ratios:

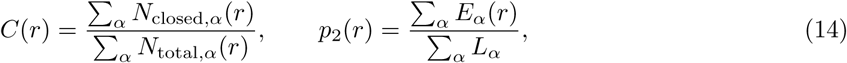

where *N*_total*,α*_ = *N*_closed*,α*_ + *N*_open*,α*_, *L_α_* is the number of eligible pairs in configuration *α*, and *α* indexes individual traces or cells. For a complete chain with all pairs eligible, 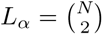. The corresponding ensemble expectations define the theoretical observables. We distinguish the pooled transitivity *C* from the conditional arithmetic mean *C̅* of individual *C_α_* values over configurations with at least one connected triple. The latter weights each such configuration equally and is not generally equal to *C*. We use pooled observables for contact-recovery inference throughout.

### Gaussian polymer as a reference model

We consider an ideal Gaussian polymer comprising *N* loci connected by *N −* 1 independent isotropic Gaussian bond vectors of root-mean-square length *b* [61, 62]. The displacement vector **u** = **R***_i_*_+*s*_ − **R***_i_* between loci separated by *s* bonds has the probability density

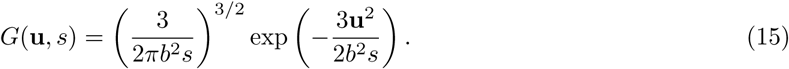

The theoretical ensemble transitivity is determined by the dimensionless radius *ε* = *r/b* and the number of loci *N*. The root-mean-square radius of gyration of the discrete chain is 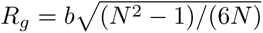 [61].

The parameters are defined at the genomic sampling scale. For a regular genomic step Δ*g*, a chain of *N* sampled loci has *N −* 1 effective bonds and spans *L_g_* = (*N −* 1)Δ*g*. The parameter *b* represents the root-mean-square bond length of the Gaussian reference at this resolution, not the microscopic contour length or necessarily the Kuhn length of chromatin. We also use *A* = *b*^2^*/*Δ*g* to characterize the effective mean-square displacement per genomic kilobase in this reference model.

#### Finite-chain calculation

For three contour-ordered loci *i < j < k*, let *s* = *j − i*, *t* = *k − j*, **u** = **R***_j_ −* **R***_i_* and **v** = **R***_k_ −* **R***_j_*. Their joint displacement density factorizes as *G*(**u***, s*)*G*(**v***, t*). Write *x* = *|***u***|*, *y* = *|***v***|* and *z* = *|***u** + **v***|*. For each pair (*s, t*), define

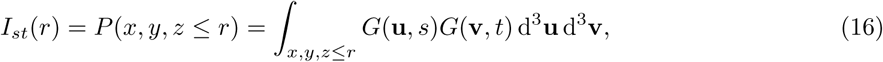

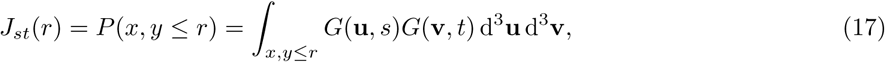

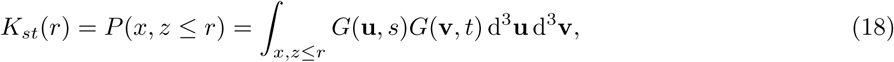

where the integrals are taken over the indicated domains. There are *w_st_* = *N* − *s* − *t* placements of the ordered set of loci. Summing over the contour and using reversal symmetry gives the exact finite-chain expression

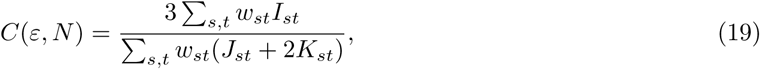

where each sum runs over *s, t ≥* 1 with *s* + *t ≤ N −* 1. The probabilities can be evaluated by radial quadrature. The derivation and reduction to radial integrals are given in the Supplementary Material.

#### Estimation of effective chromatin dimensions

For a Gaussian chain, the probability of contact between two loci separated by *s* bonds is obtained by integrating the propagator in Eq. (15) over a sphere of radius *r* [31, 63]. Since a chain of *N* loci contains *N − s* pairs separated by *s* bonds, the expected fraction of pairwise contacts is

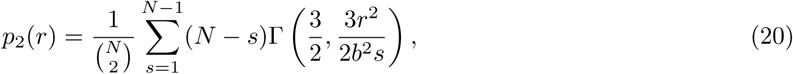

where Γ(*a, z*) denotes the regularized lower incomplete gamma function.

We obtain two estimates of the effective Gaussian bond length, *b*_2_ and *b*_3_, from the pair-contact fraction and transitivity, respectively.

The pair-based estimate, *b*_2_, is obtained by fitting Eq. (20) to the experimental pooled pair-contact fraction using unweighted least squares at sampled radii between 50 and 1,000 nm. The transitivity-based estimate, *b*_3_, is obtained by fitting the analytical pooled Gaussian-chain transitivity curve to the experimental conditional mean transitivity *C̅*(*r*), using the former as an approximation, over the range max(100 nm*, b*_2_) *< r ≤* 1, 000 nm. The restricted range reduces the influence of sparse graphs and localization error. For the transitivity fit, the squared residuals are weighted by the local radius spacing (the numerical gradient of the fitted radius grid). Each fit has *b* as the only adjustable parameter, although the lower fitting bound for *b*_3_ depends on *b*_2_. Agreement between these estimates is consistent with a common effective spatial scale but does not constitute proof of Gaussian statistics. Uncertainties in *b*_2_ and *b*_3_ are estimated by 1,000 paired nonparametric bootstrap resamples of the spatial traces, refitting both parameters, including the data-dependent lower bound, in every resample. Error bars represent the standard deviation of successful bootstrap estimates.

Since the fitted bond length depends on the genomic sampling step Δ*g*, we use the Gaussian scaling relation 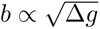 to rescale the estimates to a common reference step of 4 kb:

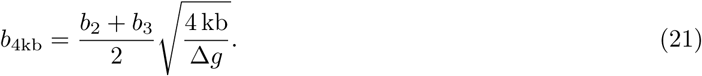

### Numerical inference of capture parameters

We infer the effective capture radius *r_c_* and contact recovery probability *p_c_* within the hard-cutoff observation model defined by Eq. (2). For each spatial reference, we construct contact graphs over a range of spatial thresholds *r* and calculate the corresponding pooled pair-contact fraction *p*_2,F_(*r*) and transitivity *C*_F_(*r*). For the matched scHi-C dataset, we calculate *p*_2,H_ and *C*_H_ from the observed contact graphs using the same definitions of eligible loci and contacts.

#### Parameter estimation

We construct two candidate recovery-probability curves:

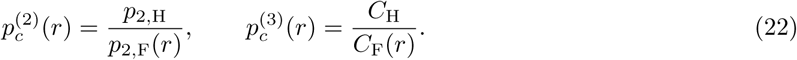

The capture parameters are determined by finding a common solution satisfying 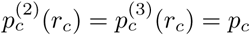 subject to the physical constraint 0 *< p_c_* ≤ 1 and nonzero denominators. All candidate intersections on the sampled radius grid are sought by piecewise-linear interpolation; only unique physically admissible solutions are retained. The inversion uses empirical FISH curves directly and does not require an explicit polymer model or an estimate of the effective bond length.

Each point on the candidate curves represents a different hard-cutoff observation model, rather than a distance-dependent recovery probability. The observed scHi-C statistics remain fixed throughout the inversion. The inference procedure is illustrated in Fig. 1b.

#### Uncertainty estimation

Uncertainty in the inferred parameters is assessed by independently resampling whole FISH traces and whole scHi-C cells and repeating the inversion. For datasets with bootstrap uncertainty estimates, confidence intervals are calculated as the 2.5th and 97.5th percentiles of the parameter distributions conditional on obtaining a unique physically admissible solution. The bootstrap procedure is described below; the complete estimates, confidence intervals and admissible-replicate counts are reported in Supplementary Table S7.

### Alternative approaches to capture-radius estimation

We compare the joint inference from *p*_2_ and *C* with three alternative approaches, two based on the genomic-distance dependence of pairwise contact probability, *P* (*s*), and one based on contact-map correlation.

For a Gaussian polymer with a hard-cutoff capture radius *r_c_* and contact recovery probability *p_c_*, the probability of observing a Hi-C contact between two loci separated by *s* genomic sampling steps is

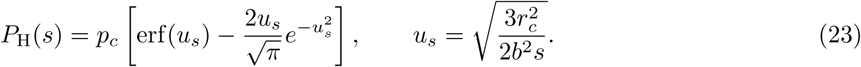

The bond length *b* is determined independently from FISH, while *r_c_* and *p_c_* are obtained by fitting the experimental *P* (*s*) curve (see also [16]). The experimental contact probability is calculated as the fraction of eligible bin pairs at separation *s* that form an observed contact across all cells.

In the synthetic benchmark, *b* = *b*_2_ is calibrated from the independent spatial reference, weighting the theoretical contact probabilities by the number of observed spatial pairs at each genomic separation when computing the pooled pair-contact fraction. We fit *r_c_* and *p_c_* by maximizing the binomial composite likelihood of observed binary edges across genomic separations, using the number of eligible pair observations as the denominator (Supplementary Sections 4.7 and 5.2).

The second approach follows Polovnikov and Starkov [17], who infer the capture radius from the position and depth of the minimum in the logarithmic derivative d log *P* (*s*)*/*d log *s*, using a polymer model with loop extrusion and a Gaussian capture kernel. Since a constant multiplicative recovery probability cancels in the logarithmic derivative, this approach provides an estimate of the capture radius but not of *p_c_*. The radii are reported using their original kernel definitions. We used the authors’ implementation (https://github.com/kipolovnikov/loop-density-hic, commit bef90aa) for the synthetic benchmark.

The third approach maximizes the Pearson correlation between corresponding defined upper-triangular entries of pooled spatial proximity and Hi-C maps on a common genomic grid [14, 15]. Each spatial map entry is normalized by the number of eligible trace observations for that pair. We also record the span of radii within 0.01 of the maximum correlation as a descriptive measure of the flatness of the objective, not a confidence interval. The correlation does not identify a uniform multiplicative recovery probability. For experimental comparisons, we prioritize the correlation-based estimate and report a dip-based estimate only when the minimum is resolvable and the fit admissible.

### Experimental datasets and preprocessing

#### Spatial tracing

We use human chromatin-tracing data from Bintu et al. at 30-kb resolution [2], two 10-kb and one 2-kb ORCA datasets from the *Drosophila* BX-C region [3], and mESC chromatin-tracing datasets at several genomic resolutions. The mESC spatial references comprise 30-kb *Sox2* and *HoxA* regions [47], 25-kb traces of 20 genomic regions [57], and 5-kb traces from Huang et al. (129 and CAST alleles analyzed separately) [64] and Murphy et al. (pooled biological replicates of the *HoxA* region) [43]. Human and *Drosophila* traces are used for Gaussian-chain calibration (Supplementary Table S4); *Drosophila* and mESC traces are used for capture-parameter inference and synthetic benchmarks. Contact graphs are constructed by thresholding Euclidean distances between detected loci. Missing loci are not imputed, and their original genomic indices are retained. Although polymer-informed methods for reconstructing incomplete chromatin distance matrices are available [56], we restrict our analysis to experimentally detected loci to avoid introducing model-dependent biases into the spatial reference. For Takei data, contacts are evaluated within each of the 20 regions, without inter-region edges. Dataset identifiers, genomic coordinates and preprocessing are provided in Supplementary Table S2 and Section 4.2.

#### Single-cell Hi-C

For capture-parameter inference, we use 20 BG3 cells from *Drosophila* snHi-C [26] and three mESC datasets: 280 G1 stage scHi-C cells from Nagano et al. [52], 288 scNanoHi-C cells [53], and 94 scHi-C cells from Lee et al. [54]. The raw cis contact counts are aggregated on genomic grids matched to the spatial reference (10 kb for *Drosophila*; 5, 25 and 30 kb for mESCs). An observed edge requires at least one valid off-diagonal contact on the matched grid. FISH denominators count detected eligible pairs, whereas Hi-C denominators use the complete matched grid. For the shorter *Drosophila* interval, native 2-kb spatial contacts are aggregated onto the 10-kb grid: a coarse bin pair is in contact if at least one eligible constituent fine-scale pair is in contact. The two modalities are compared at the ensemble level rather than cell by cell. The *Drosophila* ORCA and snHi-C populations are not cell-type matched (embryos and BG3 cells, respectively). For scNanoHi-C, the primary protocol comparison uses directly ligated fragment pairs only, with all-pair concatemer decomposition evaluated separately. For dip-based radius estimation, 188 Lee mouse neural progenitor cells and mESC bulk Hi-C data from Bonev et al. [55] are analyzed separately from the matched mESC protocol comparisons. Dataset-specific processing, genome assembly mapping and quality control are described in Supplementary Table S3 and Section 4.2.

### Numerical implementation and validation

Exact finite-chain transitivity is evaluated using radial Gauss–Legendre quadrature and checked against independent Monte Carlo simulations of Gaussian chains. Details of the quadrature, simulation parameters and comparison are given in Supplementary Sections 2 and 3 and Fig. S1.

#### Synthetic contact networks

To assess parameter recovery, synthetic Hi-C networks are generated from spatial traces by independently sampling each eligible edge with probability *P*_rec_(*d*), using known input parameters. The hard-cutoff kernel *p_c_***1***_d≤rc_* tests recovery under the assumed observation model; the Gaussian kernel 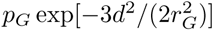 tests sensitivity to a different capture law, where *r_G_* is its width and *p_G_* its peak recovery probability. All joint inversions use a hard cutoff, including those with a Gaussian generating kernel. Independent subsets of conformations are used to generate synthetic contacts and construct the reference curves. In a second benchmark, hard-cutoff networks are generated from ideal Gaussian chains, experimental *Drosophila* ORCA traces and mESC chromatin traces of the *HoxA* region [43]; all applicable estimators are applied to the same simulated contacts. The number of synthetic scHi-C cells is varied while the spatial reference is held fixed. Details of the parameter grid, repeats, kernel definitions and admissibility criteria are given in Supplementary Sections 5.1 and 5.2 and Figs. S7 and S8.

#### Sensitivity of parameter inference

To assess robustness, we vary one input at a time, keeping the other modality fixed. FISH perturbations use HCT116 34–37 Mb Aux – spatial traces and a fixed synthetic contact dataset generated from 60 independent traces with a hard cutoff of 300 nm and recovery probability 0.2. The scHi-C cell and read-pair subsampling analyses use experimental contact data. We add independent Gaussian noise to FISH coordinates; subsample whole FISH traces, preserving their native missing-locus masks; subsample QC-passing scHi-C cells; downsample matched-region valid read pairs within a fixed cohort; and remove FISH loci using nested random masks. For each experiment we normalize the inferred parameters to the corresponding unperturbed baseline. For the experimental FISH perturbations, localization error is reported as the nominal mean 3D displacement, not the per-coordinate Gaussian standard deviation used in the synthetic tests (Supplementary Sections 4.11 and 5.3). We summarize the mean and standard deviation over successful inversions among 100 repeats.

#### Bootstrap standard deviations and 95% confidence intervals

Uncertainty in the pair–triple estimates was quantified using 1,000 whole-trace/whole-cell bootstrap replicates for each comparison. FISH traces or cells were resampled with replacement to the original population size. All capture radii were recomputed from the same resampled cells, thereby preserving within-cell dependence across the radius curve. For datasets containing multiple accessions, resampling was performed independently within each accession stratum, after which the additive configuration counts were pooled. For the Huang et al. allelic comparisons, the same resampled cell population was used for the 129 and CAST analyses, but the two alleles were not averaged.

Hi-C cells were resampled independently of the FISH data, again with replacement and to the original number of cells. The implementation used multinomial whole-cell counts, which are equivalent to independent whole-cell sampling with replacement. The complete recovery-curve calculation and intersection procedure were repeated independently for every bootstrap replicate. Both uncertainty summaries were conditional on a bootstrap replicate producing a unique valid intersection. If *θ̂_b_* denotes an accepted bootstrap estimate of either *r_c_* or *p_c_*, its standard deviation was calculated as the sample standard deviation

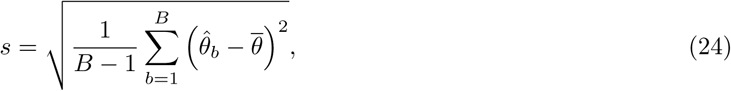

where *B* is the number of accepted replicates. Thus, the SD describes the spread of accepted bootstrap estimates and was not divided by 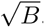.

The 95% confidence intervals were percentile bootstrap intervals given by the 2.5th and 97.5th percentiles of the accepted bootstrap estimates,

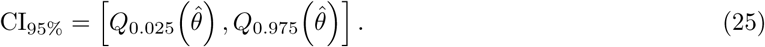

These intervals are generally asymmetric. They were displayed around the original point estimate, not around the bootstrap mean, and were not approximated by *±*1.96 SD.

#### S1 Text. Supplementary information

Analytical derivations, supplementary methods, synthetic benchmarks, additional experimental results, and supplementary figures and tables.

## Data and code availability

Drosophila snHi-C BG3 data from Ulianov et al. [26] are available in the NCBI Gene Expression Omnibus (GEO) under accession number GSE131811. mESC scHi-C data from Nagano et al. [52] are available under accession number GSE94489 while scHi-C data from Lee et al. [54] are available under accession number GSE210585. mESC scNanoHi-C data from Li et al. [53] are available under accession number GSE217189. Multiplexed FISH datasets are listed in Supplementary Table S2. The Python code for computing contact transitivity, analyzing chromatin imaging and single-cell Hi-C data, and inferring the effective capture radius and contact recovery probability is publicly available at https://github.com/vladmd22/sc-contact-n-radius.

## Author contributions

K.E.P. conceived and designed the study. A.C. and V.M. performed the analysis. All authors interpreted the results and wrote the manuscript.

