## Supplementary Materials for "Closed, open, and missed: contact transitivity reveals chromatin geometry and recovery efficiency in single-cell Hi-C"

#### Contents



**1 Analytical results 2**
- 1.1 Model and definitions 2
- 1.2 Pair-contact probability 2
- 1.3 Geometrical reference: uniformly distributed points 3
- 1.4 Three-point statistics of a Gaussian chain 3
- 1.5 Spatial regimes of transitivity 3
  - 1.5.1 Discrete-chain limit 3
  - 1.5.2 Continuous-chain limit 4
  - 1.5.3 Finite-size limit 7
- 1.6 Summary of analytical predictions 7

**2 Semi-analytical model for a finite discrete chain 7**

**3 Direct numerical simulations 8**

**4 Experimental data processing and model comparison 9**
- 4.1 Datasets and contact statistics 9
- 4.2 Dataset-specific preprocessing 10
- 4.3 Accounting for missing loci 10
- 4.4 Estimation of the effective bond length 11
- 4.5 Calibration of single-cell Hi-C 11
- 4.6 Alternative approaches to capture-radius estimation 12
- 4.7 Scale-dependent deviations from Gaussian statistics 13
- 4.8 Comparison with published capture radii 13
- 4.9 Comparison with published recovery efficiencies 15
- 4.10 Sensitivity of transitivity to experimental sampling 15
- 4.11 Sensitivity of capture-parameter inference to experimental sampling 16
- 4.12 Capture-parameter estimates for experimental datasets 16

**5 Validation on synthetic contact networks 19**
- 5.1 Recovery of known contact-detection parameters 19
- 5.2 Comparison with alternative capture-radius estimators 20
- 5.3 Sensitivity to localization noise, sample size and missing loci 21

### 1 Analytical results

#### 1.1 Model and definitions

We consider an ideal Gaussian chain of $N$ monomers connected by $N - 1$ bonds ($N \geq 3$). The positions $\mathbf{R}_i$, $i = 0, \ldots, N - 1$, are related by independent isotropic Gaussian bond vectors with

$$\mathbb{E}[|\mathbf{R}_{i+1} - \mathbf{R}_i|^2] = b^2. \tag{1}$$

Here, $b$ is the root-mean-square bond length and $\mathbb{E}[\cdot]$ denotes the ensemble expectation. Two distinct monomers are in contact if $|\mathbf{R}_i - \mathbf{R}_j| \leq r$.

A connected triple consists of a central monomer and two of its neighbors. It is closed if the neighbors are also in contact, and open otherwise. Each triangle contributes three closed triples, whereas an open triple has a unique central monomer. Thus,

$$N_{\text{closed}} = 3T, \qquad N_{\text{total}} = N_{\text{closed}} + N_{\text{open}}, \tag{2}$$

where $T$ is the number of triangles. Throughout the analytical calculations, transitivity is defined as the fraction of closed triples in the ensemble (pooled over conformations):

$$C(r) = \frac{\mathbb{E}[N_{\text{closed}}(r)]}{\mathbb{E}[N_{\text{total}}(r)]}. \tag{3}$$

This is distinct from the transitivity of an individual conformation $\alpha$, $C_\alpha = N_{\text{closed},\alpha}/N_{\text{total},\alpha}$, which is undefined for $N_{\text{total},\alpha} = 0$.

We derive the triple counts and transitivity in three regimes: $r \ll b$, $b \ll r \ll b\sqrt{N}$, and $r \gg b\sqrt{N}$.

#### 1.2 Pair-contact probability

We first consider the probability of contact between two monomers separated by $s$ bonds along the polymer contour. Since their displacement is the sum of $s$ independent Gaussian bond vectors, its mean-square length is $b^2 s$, and its probability density is given by the Gaussian propagator

$$G(\mathbf{a}, s) = \left(\frac{3}{2\pi b^2 s}\right)^{3/2} \exp\left(-\frac{3|\mathbf{a}|^2}{2b^2 s}\right). \tag{4}$$

Two monomers are in contact if their spatial separation does not exceed $r$. The contact probability is therefore obtained by integrating the propagator over a sphere of radius $r$:

$$\begin{aligned} P_s(r) &= \int_{|\mathbf{a}| \leq r} G(\mathbf{a}, s)\, \mathrm{d}^3\mathbf{a} \\ &= 4\pi \left(\frac{3}{2\pi b^2 s}\right)^{3/2} \int_0^r a^2 \exp\left(-\frac{3a^2}{2b^2 s}\right) \mathrm{d}a. \end{aligned} \tag{5}$$

Introducing the dimensionless integration variable $u = \sqrt{3/(2b^2 s)}\, a$, we obtain

$$P_s(r) = \frac{4}{\sqrt{\pi}} \int_0^{u_s} u^2 e^{-u^2}\, \mathrm{d}u, \qquad u_s = \sqrt{\frac{3r^2}{2b^2 s}}. \tag{6}$$

Integration by parts gives

$$P_s(r) = \operatorname{erf}(u_s) - \frac{2u_s}{\sqrt{\pi}} e^{-u_s^2}. \tag{7}$$

To obtain the fraction of pairwise contacts in the entire chain, we average this probability over all possible pairs of monomers. A chain of $N$ monomers contains $N - s$ pairs with contour separation $s$ and $\binom{N}{2}$ distinct pairs in total. Hence,

$$p_2(r) = \frac{1}{\binom{N}{2}} \sum_{s=1}^{N-1} (N - s) P_s(r). \tag{8}$$

For a given chain length, the pair-contact fraction depends only on the dimensionless contact radius $r/b$. This provides a direct way to estimate the effective bond length $b$ from experimental spatial coordinates, independently of the three-point statistics considered below.

#### 1.3 Geometrical reference: uniformly distributed points

In a homogeneous three-dimensional random geometric graph, sufficiently far from the domain boundaries, two neighbors of a given central point are independently and uniformly distributed within its contact ball [5]. By scale invariance, consider a unit ball. For the first point at distance $u$ from the center, the second point lies within unit distance of it with probability $V_\cap(u)/V_1$, where $V_1 = 4\pi/3$. The intersection of the two unit balls consists of two spherical caps:

$$V_\cap(u) = 2\pi \int_{u/2}^{1} (1 - z^2)\, \mathrm{d}z = \frac{4\pi}{3} - \pi u + \frac{\pi u^3}{12}. \tag{9}$$

Averaging over the radial density $3u^2$ of the first point gives

$$P_{\text{ball}} = \int_0^1 3u^2 \left(1 - \frac{3u}{4} + \frac{u^3}{16}\right) \mathrm{d}u = \frac{15}{32}. \tag{10}$$

Each triangle contributes three choices of the central point, whereas an open triple contributes one. Thus $P_{\text{ball}}$ is the transitivity of the homogeneous random geometric graph, independent of the ball radius.

#### 1.4 Three-point statistics of a Gaussian chain

For contour-ordered monomers $i < j < k$, let $s = j - i$, $t = k - j$, $\mathbf{X} = \mathbf{R}_j - \mathbf{R}_i$ and $\mathbf{Y} = \mathbf{R}_k - \mathbf{R}_j$. The two displacement vectors are independent, with joint density $G(\mathbf{X}, s)G(\mathbf{Y}, t)$, where $G$ is given by Eq. (4). The number of placements of a triple with fixed $s, t$ is

$$w_{st} = N - s - t, \qquad s, t \geq 1, \quad s + t \leq N - 1. \tag{11}$$

Let $\mathbf{u}$ and $\mathbf{v}$ be the displacement vectors from the chosen central monomer to the other two. For centers $i, j, k$, respectively, these are $(\mathbf{X}, \mathbf{X} + \mathbf{Y})$, $(-\mathbf{X}, \mathbf{Y})$ and $(-\mathbf{X} - \mathbf{Y}, -\mathbf{Y})$. All transformations have unit absolute Jacobian. Summing over the three choices of center and over contour separations gives

$$\begin{aligned} \rho_N^{(3)}(\mathbf{u}, \mathbf{v}) = \sum_{\substack{s,t \geq 1 \\ s+t \leq N-1}} & w_{st} \big[ G(\mathbf{u}, s) G(\mathbf{v} - \mathbf{u}, t) \\ & + G(\mathbf{u}, s) G(\mathbf{v}, t) + G(\mathbf{v} - \mathbf{u}, s) G(\mathbf{v}, t) \big]. \end{aligned} \tag{12}$$

This is a number density of triples with a designated center, normalized to $3\binom{N}{3}$ over all displacements.

The contact domains for connected and closed triples are

$$\Omega_{\text{total}}(r) = \{(\mathbf{u}, \mathbf{v}) : |\mathbf{u}|, |\mathbf{v}| \leq r\}, \tag{13}$$

$$\Omega_{\text{closed}}(r) = \{(\mathbf{u}, \mathbf{v}) : |\mathbf{u}|, |\mathbf{v}|, |\mathbf{u} - \mathbf{v}| \leq r\}. \tag{14}$$

The expected counts are

$$\mathbb{E}[N_a(r)] = \int_{\Omega_a(r)} \rho_N^{(3)}(\mathbf{u}, \mathbf{v})\, \mathrm{d}^3\mathbf{u}\, \mathrm{d}^3\mathbf{v}, \qquad a \in \{\text{total}, \text{closed}\}. \tag{15}$$

The open-triple count follows by subtraction, and $C(r)$ is given by Eq. (3).

#### 1.5 Spatial regimes of transitivity

##### 1.5.1 Discrete-chain limit

For $r \ll b$, all pair distances in $\Omega_{\text{total}}(r)$ are bounded by $2r$. Since $s, t \geq 1$, the Gaussian propagators in Eq. (12) can be replaced by their values at zero displacement, with a relative error of order $(r/b)^2$. The three-point density is therefore asymptotically constant:

$$\rho_N^{(3)}(\mathbf{u}, \mathbf{v}) \simeq 3 \left(\frac{3}{2\pi b^2}\right)^3 S_N, \qquad S_N = \sum_{\substack{s,t \geq 1 \\ s+t \leq N-1}} \frac{N - s - t}{(st)^{3/2}}. \tag{16}$$

Conditional on the formation of a connected triple, the two outer monomers are thus asymptotically independent and uniformly distributed within the contact ball centered at the central monomer. The transitivity reduces to the geometrical probability derived in Sec. 1.3:

$$C(r) \longrightarrow P_{\text{ball}} = \frac{15}{32}. \tag{17}$$

Integrating the constant density over the product of two contact balls gives

$$\mathbb{E}[N_{\text{total}}(r)] \simeq \frac{18}{\pi} S_N (r/b)^6. \tag{18}$$

The closed and open counts are respectively $15/32$ and $17/32$ of this expression to leading order. For long chains, $S_N/N \to \zeta(3/2)^2$, where $\zeta$ is the Riemann zeta function. Hence both counts scale as $N(r/b)^6$.

##### 1.5.2 Continuous-chain limit

We now consider the regime $b \ll r \ll b\sqrt{N}$, in which the contact radius is much larger than the bond length but much smaller than the spatial extent of the chain. Since the typical spatial distance between two monomers separated by $s$ bonds is $b\sqrt{s}$, a spatial distance of order $r$ corresponds to a contour separation of order $(r/b)^2$.

In this regime, the relevant contour separations are large compared with one bond, and the discrete chain can be treated as a continuous polymer. At the same time, these separations are small compared with the total chain length $N$, so that chain-end effects can be neglected to leading order. We can therefore replace the sums over $s$ and $t$ in Eq. (12) by integrals and approximate the multiplicity factor $w_{st}$ by $N$. The resulting continuum expression is used for the integrated counts; its singularities at coincident points are integrable.

Integrating the Gaussian propagator over all positive contour separations gives

$$\begin{aligned}
g(d) &= \int_0^\infty G(\mathbf{d}, s)\, \mathrm{d}s \\
&= \left(\frac{3}{2\pi b^2}\right)^{3/2} \int_0^\infty s^{-3/2} \exp\left(-\frac{3d^2}{2b^2 s}\right) \mathrm{d}s \\
&= \frac{3}{2\pi b^2 d}, \qquad d = |\mathbf{d}| > 0.
\end{aligned} \tag{19}$$

The function $g(d)$ describes the spatial density of monomers at distance $d$ from a reference monomer, integrated over all positive contour separations. Unlike in the discrete-chain limit, this density is not uniform: monomers are more likely to be found close to the reference monomer.

Substituting the integrated propagator into Eq. (12), we obtain

$$\rho_N^{(3)}(\mathbf{u}, \mathbf{v}) \simeq N \left(\frac{3}{2\pi b^2}\right)^2 \left[\frac{1}{|\mathbf{u}||\mathbf{v}|} + \frac{1}{|\mathbf{u}||\mathbf{u} - \mathbf{v}|} + \frac{1}{|\mathbf{v}||\mathbf{u} - \mathbf{v}|}\right]. \tag{20}$$

The three terms correspond to the three possible choices of the central monomer in a contour-ordered set of three monomers. The first term describes the case in which the central monomer lies between the other two along the polymer contour, while the other two terms describe the cases in which both neighbors lie on the same side of the central monomer.

**Integration over triangle side lengths.** The contact conditions depend only on the three distances between the monomers, rather than on the spatial orientation of the triple. It is therefore convenient to express the integrals in terms of the dimensionless triangle side lengths

$$x = \frac{|\mathbf{u}|}{r}, \qquad y = \frac{|\mathbf{v}|}{r}, \qquad z = \frac{|\mathbf{u} - \mathbf{v}|}{r}. \tag{21}$$

Let $\theta$ be the angle between $\mathbf{u}$ and $\mathbf{v}$. Integration over the orientation of $\mathbf{u}$ gives a factor $4\pi$, while integration over the azimuthal angle of $\mathbf{v}$ around $\mathbf{u}$ gives a factor $2\pi$. The volume element then reads

$$\mathrm{d}^3\mathbf{u}\,\mathrm{d}^3\mathbf{v} = 8\pi^2 r^6 x^2 y^2\,\mathrm{d}x\,\mathrm{d}y\,|\mathrm{d}(\cos\theta)|. \tag{22}$$

The third side of the triangle is related to the other two by the cosine rule,

$$z^2 = x^2 + y^2 - 2xy\cos\theta, \qquad |\mathrm{d}(\cos\theta)| = \frac{z}{xy}\,\mathrm{d}z. \tag{23}$$

Thus, changing the integration variable from the angle $\theta$ to the side length $z$ gives

$$\mathrm{d}^3\mathbf{u}\,\mathrm{d}^3\mathbf{v} = 8\pi^2 r^6 xyz\,\mathrm{d}x\,\mathrm{d}y\,\mathrm{d}z, \tag{24}$$

where the possible values of $z$ are restricted by the triangle inequality,

$$|x - y| \leq z \leq x + y. \tag{25}$$

Combining this volume element with the three-point density in Eq. (20), we obtain

$$\begin{aligned} \rho_N^{(3)}(\mathbf{u}, \mathbf{v})\mathrm{d}^3\mathbf{u}\,\mathrm{d}^3\mathbf{v} &\simeq 18N\left(\frac{r}{b}\right)^4 xyz\left[\frac{1}{xy} + \frac{1}{xz} + \frac{1}{yz}\right]\mathrm{d}x\,\mathrm{d}y\,\mathrm{d}z \\ &= 18N\left(\frac{r}{b}\right)^4 (x + y + z)\,\mathrm{d}x\,\mathrm{d}y\,\mathrm{d}z. \end{aligned} \tag{26}$$

Thus, in the continuous-chain limit, the density in the space of triangle side lengths is proportional to the perimeter of the triangle, $x + y + z$. In the discrete-chain limit, the spatial density is constant, and the corresponding side-length density is proportional to $xyz$. This difference reflects the spatial correlations introduced by polymer connectivity.

**Calculation of transitivity.** Since the side lengths are measured in units of the contact radius, a connected triple satisfies $x, y \leq 1$. For the triple to be closed, the additional condition $z \leq 1$ must be satisfied.

The expected numbers of connected and closed triples are therefore proportional to the following dimensionless integrals:

$$I_{\text{total}} = \int_0^1 \mathrm{d}x \int_0^1 \mathrm{d}y \int_{|x-y|}^{x+y} (x + y + z)\,\mathrm{d}z, \tag{27}$$

$$I_{\text{closed}} = \int_0^1 \mathrm{d}x \int_0^1 \mathrm{d}y \int_{|x-y|}^{\min(1,x+y)} (x + y + z)\,\mathrm{d}z. \tag{28}$$

We first calculate the integral over all connected triples. The contribution of the term $z$ is

$$J_{\text{opp}} = \int_0^1 \mathrm{d}x \int_0^1 \mathrm{d}y \int_{|x-y|}^{x+y} z\,\mathrm{d}z = \int_0^1 \mathrm{d}x \int_0^1 2xy\,\mathrm{d}y = \frac{1}{2}. \tag{29}$$

The contributions of $x$ and $y$ are equal by symmetry. Integrating the term $y$ over $z$ gives

$$\begin{aligned} J_{\text{same}} &= \int_0^1 \mathrm{d}x \int_0^1 \mathrm{d}y \int_{|x-y|}^{x+y} y\,\mathrm{d}z \\ &= 2\int_0^1 \mathrm{d}x \int_0^1 y\min(x, y)\,\mathrm{d}y \\ &= 2\int_0^1 y\left(y - \frac{y^2}{2}\right)\mathrm{d}y = \frac{5}{12}. \end{aligned} \tag{30}$$

Adding the three contributions gives

$$I_{\text{total}} = \frac{1}{2} + 2\cdot\frac{5}{12} = \frac{4}{3}. \tag{31}$$

For closed triples, all three side lengths must be smaller than unity. The integration domain is therefore symmetric under permutations of $x$, $y$ and $z$, and the three terms in the integrand make equal contributions.

The contribution of $z$ can be obtained from Eq. (29) by subtracting the region where $z > 1$. This region exists only when $x + y > 1$:

$$
\begin{aligned}
J_{\text{closed}} &= \frac{1}{2} - \int_0^1 \mathrm{d}x \int_{1-x}^1 \mathrm{d}y \int_1^{x+y} z \, \mathrm{d}z \\
&= \frac{1}{2} - \frac{1}{2} \int_1^2 (2 - q)(q^2 - 1) \, \mathrm{d}q \\
&= \frac{7}{24}.
\end{aligned}
\tag{32}
$$

Here, we introduced $q = x + y$. For a given value of $q \in [1, 2]$, the allowed interval of $x$ is $[q - 1, 1]$, which gives the factor $2 - q$ in the second line.

Consequently, the integral over closed triples is

$$
I_{\text{closed}} = 3J_{\text{closed}} = \frac{7}{8}. \tag{33}
$$

Taking the ratio of the two integrals, we obtain the limiting value of transitivity in the continuous-chain regime:

$$
C(r) \longrightarrow \frac{I_{\text{closed}}}{I_{\text{total}}} = \frac{7/8}{4/3} = \frac{21}{32}. \tag{34}
$$

The absolute numbers of triples are obtained by multiplying the corresponding integrals by the common prefactor $18N(r/b)^4$ in Eq. (26):

$$
\mathbb{E}[N_{\text{total}}(r)] \simeq 24N(r/b)^4, \tag{35}
$$

$$
\mathbb{E}[N_{\text{closed}}(r)] \simeq \frac{63}{4}N(r/b)^4, \tag{36}
$$

$$
\mathbb{E}[N_{\text{open}}(r)] \simeq \frac{33}{4}N(r/b)^4. \tag{37}
$$

Both open- and closed-triple counts thus scale as $N(r/b)^4$, in contrast to the sixth-power dependence in the discrete-chain regime.

**Dependence on the contour arrangement.** The individual terms in the three-point density also allow us to distinguish two types of connected triples.

When the central monomer lies between its two neighbors along the polymer contour, the two displacement vectors are statistically independent. The corresponding closure probability is

$$
C_{\text{opp}} = \frac{J_{\text{closed}}}{J_{\text{opp}}} = \frac{7/24}{1/2} = \frac{7}{12}. \tag{38}
$$

When both neighbors lie on the same side of the central monomer, the two displacement vectors share a part of the polymer contour and are therefore correlated. The corresponding closure probability is higher:

$$
C_{\text{same}} = \frac{J_{\text{closed}}}{J_{\text{same}}} = \frac{7/24}{5/12} = \frac{7}{10}. \tag{39}
$$

The relative contributions of these two arrangements to the total number of connected triples are

$$
f_{\text{opp}} = \frac{1/2}{4/3} = \frac{3}{8}, \qquad f_{\text{same}} = \frac{2 \cdot 5/12}{4/3} = \frac{5}{8}, \tag{40}
$$

where the factor of two accounts for the two possible same-side arrangements. Their weighted average recovers the overall transitivity:

$$
C = f_{\text{opp}}C_{\text{opp}} + f_{\text{same}}C_{\text{same}} = \frac{21}{32}. \tag{41}
$$

##### 1.5.3 Finite-size limit

For $r \gg b\sqrt{N}$, the probability that a pair of monomers is in contact tends to one, uniformly over contour separations not exceeding $N-1$. The probability that all three contacts in a triple are present also tends to one. Hence,

$$\mathbb{E}[N_{\text{closed}}(r)] \simeq 3\binom{N}{3}, \qquad \frac{\mathbb{E}[N_{\text{open}}(r)]}{\binom{N}{3}} \to 0, \tag{42}$$

and

$$C(r) \longrightarrow 1. \tag{43}$$

#### 1.6 Summary of analytical predictions

| Regime | $C(r)$ | $\mathbb{E}[N_{\text{total}}]$ |
|---|---|---|
| $r \ll b$ | $15/32$ | $18S_N(r/b)^6/\pi$ |
| $b \ll r \ll b\sqrt{N}$ | $21/32$ | $24N(r/b)^4$ |
| $r \gg b\sqrt{N}$ | $1$ | $3\binom{N}{3}$ |

Table S1: Asymptotic transitivity and leading connected-triple counts for a sufficiently long Gaussian chain. The intermediate regime requires separation of the bond and chain-size scales.

The two crossovers reflect the transition from discrete to continuous polymer statistics and the finite spatial extent of the chain. For short chains, the crossovers may overlap.

### 2 Semi-analytical model for a finite discrete chain

For three contour-ordered monomers, define $x = |\mathbf{X}|/b$, $y = |\mathbf{Y}|/b$ and $z = |\mathbf{X} + \mathbf{Y}|/b$, and let $\varepsilon = r/b$. At fixed contour separations $s, t$, the independent lengths $x, y$ have Maxwell densities

$$f_s(x) = 4\pi x^2 \left(\frac{3}{2\pi s}\right)^{3/2} \exp\left(-\frac{3x^2}{2s}\right), \qquad x \geq 0, \tag{44}$$

and $f_t(y)$, respectively. Since the relative angle $\theta$ satisfies $z^2 = x^2 + y^2 + 2xy\cos\theta$ and $\cos\theta$ is uniform on $[-1, 1]$, the probability of the third contact is

$$h_\varepsilon(x, y) = \Pr(z \leq \varepsilon \mid x, y) = \begin{cases} 0, & \varepsilon \leq |x - y|, \\ \dfrac{\varepsilon^2 - (x - y)^2}{4xy}, & |x - y| < \varepsilon < x + y, \\ 1, & \varepsilon \geq x + y. \end{cases} \tag{45}$$

Summing over contour separations defines the radial number density

$$F_N(x, y) = \sum_{\substack{s,t \geq 1 \\ s+t \leq N-1}} w_{st} f_s(x) f_t(y). \tag{46}$$

It is symmetric under exchange of $x$ and $y$ and integrates to $\binom{N}{3}$.

We calculate open triples directly, distinguishing middle-centered triples ($x, y \leq \varepsilon < z$) from end-centered triples ($x, z \leq \varepsilon < y$ or $y, z \leq \varepsilon < x$):

$$O_{\text{mid}}(r) = \int_0^\varepsilon \int_0^\varepsilon F_N(x, y)[1 - h_\varepsilon(x, y)]\,\mathrm{d}y\,\mathrm{d}x, \tag{47}$$

$$O_{\text{end}}(r) = \int_0^\varepsilon \int_\varepsilon^{2\varepsilon} F_N(x, y) h_\varepsilon(x, y)\,\mathrm{d}y\,\mathrm{d}x. \tag{48}$$

The two end-centered contributions are equal by contour reversal. The upper limit $2\varepsilon$ follows from the triangle inequality.

The expected number of sets with $x, y \leq \varepsilon$, regardless of the third contact, is

$$J_N(r) = \sum_{\substack{s,t \geq 1 \\ s+t \leq N-1}} w_{st} F_s(\varepsilon) F_t(\varepsilon), \tag{49}$$

where the Maxwell cumulative distribution is

$$F_s(\varepsilon) = \int_0^{\varepsilon} f_s(x)\, \mathrm{d}x = \frac{\gamma(3/2, 3\varepsilon^2/(2s))}{\Gamma(3/2)}. \tag{50}$$

Here, $\gamma$ and $\Gamma$ are the lower incomplete and complete gamma functions, respectively. Since $J_N - O_{\mathrm{mid}}$ counts triangles, we obtain

$$\begin{aligned} \mathbb{E}[N_{\mathrm{closed}}(r)] &= 3(J_N - O_{\mathrm{mid}}), \\ \mathbb{E}[N_{\mathrm{open}}(r)] &= O_{\mathrm{mid}} + 2O_{\mathrm{end}}. \end{aligned} \tag{51}$$

Equation (3) then gives

$$C(r) = \frac{3(J_N - O_{\mathrm{mid}})}{3J_N - 2O_{\mathrm{mid}} + 2O_{\mathrm{end}}}. \tag{52}$$

Only the two radial integrals in Eqs. (47) and (48) require numerical quadrature. Direct integration of the open counts avoids cancellation between nearly equal total and closed counts at large radii. The radial integrals are evaluated by tensor-product Gauss–Legendre quadrature with 256 nodes per radial variable. For chains of $N = 50, 100, 200$ monomers and 40 logarithmically spaced contact radii $0.1 \leq r/b \leq 50$, increasing the order to 512 changes $C$ by less than $3.3 \times 10^{-6}$. The absolute differences in the mean open and closed counts, normalized by $\binom{N}{3}$ and $3\binom{N}{3}$, respectively, are below $5.0 \times 10^{-6}$.

### 3 Direct numerical simulations

Independent chain conformations are generated with $\mathbf{R}_0 = 0$ and

$$\Delta\mathbf{R}_i \sim \mathrm{N}(\mathbf{0}, b^2\mathbf{I}_3/3), \qquad \mathbf{R}_{i+1} = \mathbf{R}_i + \Delta\mathbf{R}_i, \quad i = 0, \ldots, N-2, \tag{53}$$

where $\mathbf{I}_3$ is the identity matrix. Distances are measured in units of $b$. For each unordered set of three monomers, let $d_{(1)} \leq d_{(2)} \leq d_{(3)}$ be its sorted pair distances. Then

$$N_{\mathrm{closed}}(r) = 3 \sum_{i<j<k} \mathbf{1}_{\{d_{(3)} \leq r\}}, \tag{54}$$

$$N_{\mathrm{open}}(r) = \sum_{i<j<k} \mathbf{1}_{\{d_{(2)} \leq r < d_{(3)}\}}, \tag{55}$$

where $\mathbf{1}$ denotes the indicator function. Cumulative histograms of the middle and largest distances allow the same conformations to be used for all radii.

The transitivity is estimated by pooling triple counts over all simulated chain conformations:

$$\widehat{C}(r) = \frac{\sum_\alpha N_{\mathrm{closed},\alpha}(r)}{\sum_\alpha N_{\mathrm{total},\alpha}(r)}. \tag{56}$$

Here, $\alpha$ indexes individual chain conformations. For comparison, we also compute the conditional mean $\overline{C} = \mathbb{E}[C_\alpha \mid N_{\mathrm{total},\alpha} > 0]$ and median of $C_\alpha$, and record the fraction of conformations with $N_{\mathrm{total},\alpha} > 0$. We simulated 10 000, 5 000, and 2 000 independent chains with $N = 50$, 100, and 200 monomers, respectively, using $b = 1$ and a fixed random seed (42, combined with $N$ for each ensemble). For each conformation we evaluated 40 logarithmically spaced radii between $0.1b$ and $50b$. Figure S1 compares the semi-analytical results with direct simulations for the pair-contact fraction, mean open- and closed-triple counts, and pooled transitivity. Error bars indicate one standard error across independent conformations; for pooled transitivity the standard error is estimated by the delta method for the ratio of counts. The root-mean-square differences in $C$ for $r/b \geq 0.3$ are below 0.003 for all three chain lengths. At smaller radii, the statistical uncertainty is larger because connected triples are rare.

To account for missing loci in experimental traces, we draw the number of retained monomers from the empirical distribution of detected loci and select them uniformly without replacement. This assumes that detection is independent of the underlying conformation; the contact statistics are then computed on the retained monomers.

### 4 Experimental data processing and model comparison

#### 4.1 Datasets and contact statistics

The spatial datasets comprise human chromatin traces [1], *Drosophila* ORCA traces [13, 14], and mouse embryonic stem cell (mESC) chromatin traces from several studies. Spatial datasets are listed in Table S2; single-cell and bulk Hi-C datasets are listed in Table S3.

The spatial traces are analyzed without imputation. Missing loci retain their original positions in the genomic grid, and only pairs of detected loci contribute to spatial contact counts. For Gaussian-chain calibration, the radius grid comprises 30 approximately logarithmically spaced radii from 50 to 1000 nm. Capture-parameter estimates use the spatial reference evaluated on its analysis-specific radius grid. For each trace $\alpha$, let $m_\alpha$ be the number of detected loci and $E_\alpha(r)$ the number of contacts at radius $r$. The pooled pair-contact fraction is

$$p_2(r) = \frac{\sum_\alpha E_\alpha(r)}{\sum_\alpha \binom{m_\alpha}{2}}. \tag{57}$$

Transitivity is evaluated as the ratio of the sums of closed and connected triple counts over all retained traces, as in Eq. (3). Traces with no connected triples contribute zero to both counts and are excluded from the conditional mean and median of individual transitivity values.

Table S2: Spatial-tracing datasets used in the analyses. Genomic step refers to the native imaging grid. Human region names follow the dataset labels; mouse coordinates are in mm10 and Drosophila coordinates in dm3. Merged samples are unions of the indicated replicates, not independent datasets.

| Source / cell type | Condition | Region | Step | Source identifier |
| --- | --- | --- | --- | --- |
| Bintu / HCT116 | Aux+ | chr21:34–37 Mb | 30 kb | 4DNES67C81FH |
| Bintu / HCT116 | Aux- | chr21:34–37 Mb | 30 kb | 4DNES4AGJSQY |
| Bintu / HCT116 | Aux+ | chr21:28–30 Mb | 30 kb | 4DNESGAO6AWG |
| Bintu / HCT116 | Aux- | chr21:28–30 Mb | 30 kb | 4DNES6ZQ6SWJ |
| Bintu / A549 | WT | chr21:28–30 Mb | 30 kb | 4DNESL619Z5V |
| Bintu / K562 | WT | chr21:28–30 Mb | 30 kb | 4DNEST5FUQKC |
| Bintu / IMR90 | WT | chr21:28–30 Mb | 30 kb | 4DNES4XDIR9E |
| Bintu / IMR90 | WT | chr21:18–20 Mb | 30 kb | 4DNES97DWLA6 |
| Mateo / embryos | WT, reps. 1–2 | chr3R:12.20–12.90 Mb | 10 kb | BXC-ORCA-data, WT 10-kb files |
| Mateo / embryos | WT, rep. 1 | chr3R:12.634–12.765 Mb | 2 kb | BXC-ORCA-data, WT 2-kb file |
| Hafner / E14 mESC | WT | chr3:33.30–36.18 Mb (Sox2) | 30 kb | 4DNFIA63SK83 |
| Hafner / E14 mESC | WT | chr6:50.50–52.78 Mb (HoxA) | 30 kb | 4DNFILYJ6RJ7 |
| Takei / E14 mESC | Reps. 1–2 | 20 regions of 60 loci | 25 kb | Zenodo 3735329 |
| Huang / mESC | 129, CAST alleles | chr3:34.601–34.806 Mb (Sox2) | 5 kb | 4DNFI2RCYFJU; 4DNFI9KE6AII |
| Murphy / mESC | Reps. 1–2 | chr6:52.090–52.350 Mb (HoxA) | 5 kb | 4DNFIKV75N54; 4DNFI7XAFWPA |
| Jensen / mESC | CARGO-VPR activated | chr5:98.151–98.351 Mb | 5 kb | 4DNFI91MVR51 |

Human HCT116 coordinate tables: https://github.com/BogdanBintu/ChromatinImaging. ORCA coordinate tables: https://github.com/MinheeparkLab/BXC-ORCA-data. Mouse FOF-CT files are available through the 4D Nucleome Data Portal (https://data.4dnucleome.org); Takei data are available at https://zenodo.org/records/3735329.

Table S3: Contact datasets used for capture-parameter inference and alternative radius estimation. Single-cell sample sizes are given for the analyzed cohorts.

| Source | Cell type | Method | Cells | Assembly | GEO |
|---|---|---|---:|---|---|
| Ulianov et al. (2021) | BG3 | snHi-C | 20 | dm3 | GSE131811 |
| Nagano et al. (2017) | mESC | scHi-C | 1,992 | mm9 → mm10 | GSE94489 |
| Li et al. (2023) | mESC | scNanoHi-C | 288 | mm10 | GSE217189 |
| Lee et al. (2023) | mESC | scHi-C | 94 | mm10 | GSE210585 |
| Lee et al. (2023) | mNPC | scHi-C | 188 | mm10 | GSE210585 |
| Bonev et al. (2017) | mESC | Bulk Hi-C | – | | GSE96107 |

#### 4.2 Dataset-specific preprocessing

**Spatial tracing.** For *Drosophila*, we analyzed two 10-kb ORCA replicates of the BX-C region and one 2-kb replicate of the shorter interval (Table S2). Duplicate localizations of the same genomic read within each field of view and trace were resolved by retaining the high-confidence record with the largest $h$ value. Traces with fewer than three detected loci were excluded. For human chromatin, the 30-kb datasets from Bintu et al. [1] were used for Gaussian-chain calibration. For mESCs, the spatial references comprised WT Hafner Sox2 and HoxA traces, Takei 25-kb traces (two replicates and their union), Huang 5-kb Sox2 traces separated by allele, pooled Murphy 5-kb HoxA traces, and Jensen 5-kb traces under CARGO-VPR activation. The Murphy HoxA data also provided the mESC ensemble for the synthetic estimator benchmark (Sec. 5.2). Missing localizations were not imputed. The Takei pixel coordinates were converted to nanometers using 103 nm per pixel in $x, y$ and 250 nm in $z$; contacts were evaluated within each of the 20 regions, without adding inter-region edges. Other coordinates were analyzed on the nanometer scale.

**Single-cell Hi-C.** Raw unbalanced cis count matrices for *Drosophila* were obtained from the 10-kb single-cell cooler files in GSE131811 [24]. We used the 20 selected BG3 cells (Cell1–Cell20). The two native 10-kb ORCA replicates and their union were compared on the common 10-kb grid. For the shorter interval, native 2-kb FISH contacts were aggregated onto the 10-kb grid: a coarse bin pair was considered in contact if at least one constituent eligible fine-scale pair was in contact. The native 2-kb traces were also used for Gaussian-chain calibration. The ORCA and snHi-C populations are not cell-type matched; their comparison is therefore an ensemble-level calibration conditional on the spatial reference.

For mESCs, the analyzed cohorts comprised 1,992 QC-passing Nagano cells [18], 288 scNanoHi-C cells [11], and 94 Lee ESC cells [10]. The comparison used matched spatial grids at 5, 25 and 30 kb. Nagano data were mapped from mm9 to mm10 and restricted to QC-passing diploid cells grown in 2i. The scNanoHi-C data comprised three F15 replicates; cis contacts were assigned to target bins by fragment midpoint. Lee valid-pair files were processed into 1-kb cis bin pairs, with duplicate bin pairs and hotspot bins removed, and then assigned to the corresponding target bins by midpoint. For the Hafner 30-kb references, the original HoxA locus 59 (zero-based index 58) was excluded from both modalities because it lacked a contiguous unique plus-strand mapping; original indices were retained. The two matched Hafner references contained 2,355 traces over 96 loci (Sox2) and 1,943 traces over 75 loci (HoxA). Only directly ligated pairs from scNanoHi-C were used in the main protocol comparison. All-pair decomposition of concatemers was also evaluated as an alternative graph definition in Table S7; inferred parameters under this definition need not be equivalent to direct-contact recovery. All primary estimates define an observed edge by at least one valid off-diagonal contact on the matched grid. FISH denominators count detected eligible pairs, whereas Hi-C denominators use the complete matched grid (Sec. 4.3). The 188 Lee mouse neural progenitor cells and the Bonev mESC bulk Hi-C data (`https://doi.org/10.1016/j.cell.2017.09.043`) were used separately for dip-based radius estimation, rather than as matched mESC protocol comparisons.

#### 4.3 Accounting for missing loci

Let $m$ be the number of detected loci out of $N$ designed loci. Assuming that the detected subset is uniformly random conditional on $m$ and independent of conformation, the expected pair and triplet counts are multiplied by

$$\eta_k = \frac{\mathbb{E}[\binom{m}{k}]}{\binom{N}{k}}, \qquad k = 2, 3. \tag{58}$$

The triplet factor cancels in the ratio defining $C$; the pair factor cancels when the contact count is normalized by the number of detected pairs as in Eq. (57). These statements apply to the pooled observables under the stated missing-locus assumption, not necessarily to individual traces or their conditional mean. The mean and median for incomplete model traces can be evaluated by the random subsampling procedure described in Sec. 3. This is distinct from shortening the chain to $m$ monomers.

#### 4.4 Estimation of the effective bond length

We obtain two estimates of the effective Gaussian bond length $b$ from the pair-contact fraction and transitivity.

The pair-based estimate $b_2$ is determined by unweighted least squares between the observed pooled pair-contact fraction and Eq. (8), evaluated on the fitting grid between 50 and 1,000 nm. The transitivity-based estimate $b_3$ fits the theoretical pooled transitivity (Eq. (52)) to the conditional arithmetic mean $\overline{C}(r)$ of the experimental individual-trace transitivities, using only $\max(100 \text{ nm}, b_2) < r \leq 1,000$ nm. The analytical pooled curve is used as an approximation for this mean, not as an exact identity between these ensemble estimators. On the nonuniform radius grid, the squared residuals in the transitivity fit are weighted by the local radius spacing (the numerical gradient of the fitted grid). Both fits adjust only $b$, although the lower bound for $b_3$ depends on $b_2$.

For $b_2$ and $b_3$, we jointly resample whole traces with replacement 1,000 times, preserving each trace's coordinates, mask and radius dependence. Each resample is used for both fits, including recalculation of the lower fitting bound for $b_3$. The uncertainty is the standard deviation of successful bootstrap estimates (bootstrap standard error). The conditional mean used for $b_3$ is not used for joint capture inference, which uses pooled transitivity throughout.

For a regular genomic step $\Delta g$, the Gaussian model predicts $b^2 \propto \Delta g$. To compare estimates at different genomic resolutions, each bond length can be rescaled to a reference step of 4 kb by multiplying it by $\sqrt{4\,\text{kb}/\Delta g}$. The corresponding radius of gyration of a chain with $N$ loci is $R_g = b\sqrt{(N^2 - 1)/(6N)}$. The fitted lengths refer to the genomic sampling step and are not microscopic Kuhn lengths. For the compact summary used in the main text, we define

$$b_{4\text{kb}} = \frac{b_2 + b_3}{2} \sqrt{\frac{4\,\text{kb}}{\Delta g}}. \tag{59}$$

The fitted curves for all human and *Drosophila* cell-type groups are shown in Fig. S2.

#### 4.5 Calibration of single-cell Hi-C

Spatial and Hi-C contact statistics must refer to the same genomic region, genome assembly and sampling grid. The Hi-C data are represented by raw per-cell contact counts; a binary contact is defined by a specified minimum count. The same pair and triple definitions are used for both modalities, with consistent eligible genomic pairs. The pooled pair fraction and transitivity of the Hi-C networks are denoted by $p_{2,H}$ and $C_H$, respectively.

In the hard-cutoff observation model, a spatial contact at distance $d \leq r_c$ is recovered independently with probability $p_c$, whereas contacts at greater distances are not recovered. If $p_{2,F}(r)$ and $C_F(r)$ denote the spatial reference curves, independent edge recovery multiplies the expected pair count by $p_c$, the expected connected-triple count by $p_c^2$, and the expected closed-triple count by $p_c^3$. Thus, for the ensemble observables,

$$p_{2,H} = p_c p_{2,F}(r_c), \qquad C_H = p_c C_F(r_c). \tag{60}$$

The effective radius $r_c$ and recovery probability $p_c$ are found by intersecting $p_{2,H}/p_{2,F}(r)$ and $C_H/C_F(r)$, subject to $0 < p_c \leq 1$ and nonzero denominators. A solution need not exist or be unique; finite-sample estimates need not obey the ensemble identities exactly. The dimensionless radius is $\varepsilon = r_c/b$ when the

Table S4: Spatial-tracing calibration at the native genomic step $\Delta g$. $N$ is the nominal number of sampled loci. RMSE values refer to the pair-contact fraction and conditional mean-transitivity fits, respectively.

| Dataset | $\Delta g$ (kb) | $N$ | $b_2$ (nm) | $b_3$ (nm) | $b_{4\mathrm{kb}}$ (nm) | RMSE $p_2$ | RMSE $\overline{C}$ |
|---|---:|---:|---:|---:|---:|---:|---:|
| IMR90, 18–20 Mb | 30 | 65 | 137.3 | 156.4 | 53.6 | 0.0136 | 0.0191 |
| IMR90, 28–30 Mb | 30 | 65 | 143.0 | 168.1 | 56.8 | 0.0177 | 0.0243 |
| A549, 28–30 Mb | 30 | 65 | 142.2 | 157.7 | 54.7 | 0.0068 | 0.0085 |
| K562, 28–30 Mb | 30 | 65 | 144.1 | 161.8 | 55.8 | 0.0070 | 0.0124 |
| HCT116, 28–30 Mb, Aux− | 30 | 65 | 150.0 | 169.2 | 58.3 | 0.0098 | 0.0087 |
| HCT116, 28–30 Mb, Aux+ | 30 | 65 | 172.9 | 195.5 | 67.2 | 0.0079 | 0.0062 |
| HCT116, 34–37 Mb, Aux− | 30 | 83 | 120.5 | 142.4 | 48.0 | 0.0168 | 0.0290 |
| HCT116, 34–37 Mb, Aux+ | 30 | 83 | 154.4 | 190.6 | 63.0 | 0.0166 | 0.0232 |
| ORCA, 2 kb, rep. 1 | 2 | 52 | 108.8 | 96.5 | 145.2 | 0.0736 | 0.0211 |
| ORCA, 10 kb, rep. 1 | 10 | 70 | 168.8 | 170.9 | 107.4 | 0.0047 | 0.0134 |
| ORCA, 10 kb, rep. 2 | 10 | 70 | 150.6 | 131.3 | 89.1 | 0.0343 | 0.0151 |

Gaussian reference is used. The comparison assumes that the spatial reference adequately represents the Hi-C population on the matched grid; it does not require the same individual cells to be measured. For each experimental FISH–Hi-C comparison, we used 1,000 nonparametric bootstrap resamples: whole spatial traces and whole Hi-C cells were sampled independently with replacement. All intersections of the piecewise-linear candidate curves were retained; only unique physically admissible estimates enter the uncertainty summary. Point estimates are obtained from the original pooled counts. Conditional 95% confidence intervals are the 2.5th and 97.5th percentiles of estimates from unique admissible bootstrap solutions. The number of successful inversions is reported in Table S7. The contact-network statistics for the two *Drosophila* regions are illustrated in Fig. S3.

#### 4.6 Alternative approaches to capture-radius estimation

**Direct fitting of the contact probability curve.** As an alternative to joint inference from $p_2$ and $C$, we use the dependence of the pair-contact probability on genomic separation $P(s)$ (see also 21). Here, $s$ is the separation in genomic sampling steps. For scHi-C, $P_{\mathrm{H}}(s)$ is the number of observed binary contacts at separation $s$ divided by the number of eligible bin pairs at that separation, with both counts pooled over cells. Thus, multiple reads supporting the same edge do not increase its contribution to the contact probability.

For a Gaussian polymer with a hard-cutoff capture radius $r_c$, Eq. (7) gives

$$P_{\mathrm{H}}(s) = p_c \left[ \operatorname{erf}(u_s) - \frac{2u_s}{\sqrt{\pi}} e^{-u_s^2} \right], \qquad u_s = \sqrt{\frac{3r_c^2}{2b^2 s}}. \tag{61}$$

The bond length $b = b_2$ is determined independently from FISH. In the benchmark, the theoretical pair-contact curve is averaged using the number of observed spatial pairs at each genomic separation as weights, and the two capture parameters are fitted by binomial composite likelihood (Sec. 5.2), subject to $r_c > 0$ and $0 < p_c \leq 1$. At large separations, $P_{\mathrm{H}}(s) \propto p_c (r_c/b)^3 s^{-3/2}$, so the amplitude of this asymptotic regime alone cannot determine $r_c$ and $p_c$ separately.

**Inference from the logarithmic derivative of $P(s)$.** We also apply the method of Polovnikov and Starkov [20], using the implementation provided by the authors at `https://github.com/kipolovnikov/loop-density-hic`. Their polymer model incorporates loop extrusion and a Gaussian capture kernel. The position and depth of the local minimum in

$$D(S) = \frac{\mathrm{d} \log P(S)}{\mathrm{d} \log S} \tag{62}$$

constrain the loop period and the effective fragment length $v_0^{\text{eff}}$. Here, $S$ denotes genomic separation in genomic units (kb). In the convention of Polovnikov and Starkov [20], the Gaussian capture radius (denoted here by $r_G$ to distinguish it from the hard cutoff $r_c$) is

$$r_G = b_g \sqrt{\frac{3v_0^{\text{eff}}}{2}}, \qquad K(d) = \exp\left(-\frac{3d^2}{2r_G^2}\right), \tag{63}$$

where $b_g$ is the spatial scaling coefficient, with units of length per square root of genomic length. For a Gaussian chain sampled at a genomic step $\Delta g$, $b_g = b/\sqrt{\Delta g}$. A constant multiplicative recovery probability cancels in $D(S)$; this method therefore does not estimate $p_c$. We retain the original Gaussian radius definition without converting it to a hard cutoff. The method requires sufficient short-range resolution and a resolved minimum in the logarithmic derivative.

**Correlation maximization.** For each threshold $r$, we compute the pooled proximity map from FISH, normalizing each bin pair by its number of eligible trace observations. We compare its upper-triangular entries with the corresponding observed Hi-C contact frequencies using Pearson correlation, omitting undefined pair entries. The maximum over the radius grid defines the correlation estimate of the capture radius. The span of radii whose correlation is within 0.01 of the maximum characterizes the flatness of the objective; it is not a statistical confidence interval. A positive uniform factor in the Hi-C contact map has no effect on Pearson correlation and therefore this method does not estimate $p_c$.

#### 4.7 Scale-dependent deviations from Gaussian statistics

To examine whether the agreement of integrated contact statistics with an ideal Gaussian polymer extends to individual genomic separations, we computed the radial distance distribution $\rho(r \mid s)$ from the held-out *Drosophila* and mESC FISH traces described in Section 5.2. For an ideal Gaussian chain,

$$\rho_{\text{G}}(r \mid s) = 4\pi r^2 \left(\frac{3}{2\pi b^2 s}\right)^{3/2} \exp\left(-\frac{3r^2}{2b^2 s}\right), \tag{64}$$

where $s$ is expressed in genomic sampling steps and $b$ is the effective step length calibrated from the pooled FISH contact fraction. We additionally compared the empirical distributions with Gaussian-chain radial distributions whose median was matched separately at each genomic separation.

Both datasets exhibit scale-dependent deviations from the pooled Gaussian reference (Fig. S4). At a cutoff of 150 nm, the empirical contact probability relative to the Gaussian prediction increases from 0.42 to 2.32 in *Drosophila* and from 0.55 to 4.48 in mESC between 10 and 160 kb. Differences in distribution shape persist even after matching the local median. Thus, deviations of opposite sign at different genomic separations may partially compensate in pooled contact statistics, whereas inference based on the shape of $P(s)$ remains sensitive to these deviations.

#### 4.8 Comparison with published capture radii

Published spatial contact thresholds and estimates of Hi-C capture radii are summarized in Table S5. These values have different meanings: some are inferred from contact statistics, whereas others are chosen for constructing proximity maps, calibrating imaging measurements, or reconstructing chromosome structures. We report the original radius definitions, without converting smooth capture kernels into equivalent hard cutoffs. The genomic scale and the Hi-C modality are indicated because the reported radii need not be transferable between experiments.

In the Gaussian model of Polovnikov and Starkov [20], the radius is defined by the kernel $K(d) = \exp[-3d^2/(2r_G^2)]$ and is not a hard contact threshold. Unlike calibration by the correlation of population-averaged maps, our approach uses the pair-contact fraction and transitivity of single-cell networks to constrain both the capture radius and the contact recovery probability within the assumed observation model.

Table S5: Published estimates of Hi-C capture radii and spatial contact thresholds. Radii are hard distance thresholds unless another kernel is specified. Values separated by a semicolon correspond to the genomic resolutions listed in the same order. A dash indicates that no unique Hi-C capture radius was inferred by the indicated comparison.

| Study | Radius (nm) | System | Hi-C type | Genomic scale | Method |
| --- | --- | --- | --- | --- | --- |
| *Radii inferred by fitting contact statistics* | | | | | |
| Polovnikov and Starkov (2026) [20] | $\sim 90$ (Gaussian) | Human and mouse | Bulk | Multiple datasets | Inference from the position and depth of the minimum in $d \log P(s)/d \log s$, using a polymer model with loop extrusion and a Gaussian capture kernel. |
| Sabaté et al. (2023) [21] | 150 | Human, HCT116 | Bulk | 3 kb model; 5 kb Hi-C | Matching simulated and experimental $P(s)$ over genomic separations of 5–300 kb. |
| *Thresholds optimized by comparison of FISH and Hi-C maps* | | | | | |
| Su et al. (2020) [22] | 500 (400–600) | Human, IMR90 | Bulk | 50 kb | Maximizing map correlation; broad optimum at 400–600 nm. |
| Ohishi et al. (2024) [19] | 350; 950 | mESC | Bulk | 25 kb; 500 kb | Maximizing the correlation of imaging proximity frequencies with Hi-C. |
| *Operational thresholds and imaging calibration* | | | | | |
| Mateo et al. (2019) [13] | 150 | Drosophila embryos | Bulk | ORCA 2–10 kb | Fixed threshold; robustness tested over 50–500 nm (Hi-C comparison at 3 and 10 kb). |
| Takei et al. (2021) [23] | 150; 500 | mESC | Bulk; SPRITE | 25 kb; 1 Mb | Fixed search radii for imaging proximity maps. |
| Cattoni et al. (2017) [3] | 120 | Drosophila S2 and embryos | Bulk | 10 kb Hi-C | Threshold from two-color imaging controls (99% confidence interval). |
| Finn et al. (2019) [6] | 350 | Human, HFF | Bulk | 250 kb map; $\sim$200 kb BAC probes | Colocalization threshold based on co-stained loci (95% colocalized). |
| Carstens et al. (2016) [2] | $\sim 650$ (logistic) | Mouse, Th1 | Single-cell | 500 kb | Chosen distance parameter (1.5 bead diameters) in probabilistic structure reconstruction. |
| Cheng et al. (2021) [4] | 200 | Human, Xa/Xi | Not used to set radius | 30 kb | Fixed threshold for conditional three-locus contact probabilities. |
| McCord et al. (2020) [15] | 120–150 | Review | Bulk | Various | Summary of published imaging thresholds; not a new estimate. |
| *Comparisons without inference of a unique capture radius* | | | | | |
| Wang et al. (2016) [25] | – | Human fibroblasts | Bulk | TAD scale | Relationship between mean spatial distance and Hi-C contact frequency. |
| Bintu et al. (2018) [1] | – | Human cell lines | Bulk | 30 kb | Correlation of spatial overlap and median distances with Hi-C. |

Table S6: Published estimates of contact recovery efficiency, detection sensitivity, and absolute interaction probabilities.

| Study | Reported value | Estimated quantity |
| --- | --- | --- |
| *Contact recovery efficiency* | | |
| Nagano et al. [17] | Up to 2.5% | Fraction of theoretically possible ligation products recovered by scHi-C. |
| Ulianov et al. [24] | 4.9% (mean); ~16% (maximum) | Fraction of theoretically possible ligation products recovered in Drosophila snHi-C. |
| Galitsyna and Gelfand [8] | 17% (scHi-C); ~25% (sn-m3C-seq) | Comparison of maximum contact recovery across published single-cell protocols. |
| Fiorillo et al. [7] | ~5% | Literature-based overall detection efficiency used in polymer simulations. |
| *Absolute interaction probabilities and detection sensitivity* | | |
| Li et al. [12] | 5–10% | Minimum detectable fraction of cells carrying an induced chromosomal interaction at moderate sequencing depth. |
| Jusuf et al. [9] | 1.2% (mean); 25% (maximum) | Absolute looping probabilities inferred by calibrating Micro-C against live-cell imaging. |

#### 4.9 Comparison with published recovery efficiencies

The quantities summarized in Table S6 have different definitions and are not directly comparable with $p_c$ introduced in the present study. Here, $p_c$ is the probability of observing a single-cell Hi-C contact between two loci conditional on their spatial separation not exceeding the inferred capture radius $r_c$, within the assumed observation model. This is an effective recovery probability, not the chemical efficiency of ligation alone.

#### 4.10 Sensitivity of transitivity to experimental sampling

We assessed the sensitivity of individual-cell transitivity to scHi-C sequencing depth and FISH localization uncertainty. Results are summarized by cross-cell means and standard deviations of individual transitivity values.

**Fractional valid-pair downsampling.** For each cell and analysis scope, let $c_{ij}$ be the raw counts on eligible upper-triangular pixels and let $N_0 = \sum_{i<j} c_{ij}$. To retain a fraction $f$, we sampled $N_{\mathrm{keep}} = \mathrm{round}(fN_0)$ valid pairs without replacement using a multivariate hypergeometric draw over the pixel counts. A new symmetric count matrix was then constructed, the same minimum count of one was applied, and all graph statistics were recomputed. Thus downsampling acts on read pairs rather than independently deleting edges from an existing binary graph: high-count bin pairs are more likely to remain edges after sampling.

Drosophila regional analyses used $f = 1$, 0.75, 0.5, and 0.25, with 20 random repeats below full depth; whole-genome cis analyses used five repeats. Repeats were averaged within each cell before calculating cross-cell means and sample standard deviations, excluding cells with undefined transitivity (Fig. S5).

**Localization-noise simulations.** To assess sensitivity to coordinate uncertainty, independent Gaussian noise was added to every detected ORCA coordinate:

$$\mathbf{R}'_v = \mathbf{R}_v + \boldsymbol{\eta}_v, \qquad \eta_{v,k} \sim \mathrm{N}(0, \sigma^2), \qquad \sigma = \frac{\delta}{1.6}, \tag{65}$$

where 1.6 approximates $2\sqrt{2/\pi}$, the ratio of the mean three-dimensional displacement to the per-coordinate standard deviation for isotropic Gaussian noise. The nominal mean 3D displacement $\delta$ was set to 25, 50, 100, 200, or 250 nm. Distances and $C$ curves were recomputed from the perturbed coordinates using the original radius grid and contact definition. A reference without added noise was included, and the realized mean displacement was calculated for every noise level. One noise realization per trace and level was generated using a fixed random seed before cross-trace averaging (Fig. S6). Note that $\delta$ denotes a nominal mean three-dimensional displacement, whereas the synthetic sensitivity analysis below reports the per-coordinate standard deviation $\sigma$.

#### 4.11 Sensitivity of capture-parameter inference to experimental sampling

For the sensitivity analysis in Fig. S10, we used HCT116 untreated chr21:34–37 Mb traces (11,631 traces, 83 loci) and experimental mESC scHi-C data. The FISH perturbation experiments used a fixed synthetic Hi-C comparator generated from an independent 60-trace cohort with a hard cutoff of 300 nm and recovery probability 0.2. The remaining 11,571 traces were available for the spatial trace-number sweep. The localization-noise and missing-locus sweeps used fixed 60-trace cohorts disjoint from the synthetic Hi-C cohort. Localization noise was evaluated at nominal mean displacements of 0, 25, 50, 100, 200 and 250 nm. Spatial trace-number and Nagano cell-number sweeps started at 20 cells and extended to 2,000 and 1,992, respectively. Spatial subsampling retained the native missing loci and matched mean sparsity; artificial missingness used nested random masks in initially complete traces, at missing fractions of 0, 20, 40, 60 and 80%. The Nagano and Lee sensitivity analyses used the matched 30-kb Hafner chr3 and chr6 regions. For Lee, matched-region off-diagonal valid pair counts were downsampled within the fixed 94-cell ESC cohort before binarization. The depth axis reports the retained valid pairs, not raw sequencing reads. At each stochastic setting, 100 replicates were evaluated. Estimates were normalized by the corresponding unperturbed baseline; means and sample standard deviations were computed over unique admissible inversions. These intervals describe perturbation variability, conditional on the reference cohorts, not confidence intervals for the original estimates.

#### 4.12 Capture-parameter estimates for experimental datasets

Table S7 lists the estimates for the experimental dataset comparisons, including supplementary all-pair scNanoHi-C graph definitions and the resolution-matched shorter Drosophila interval.

Table S7: Pairwise Pairs–triples estimates of capture radius $r_c$ and contact recovery $p_c$ for all 68 current FISH–Hi-C dataset pairs (61 estimable; 7 with no valid original intersection). Jensen is excluded.

| FISH dataset | Region | Res. (kbp) | Hi-C reference | $n_{\mathrm{FISH}}$ | $n_{\mathrm{Hi\text{-}C}}$ | $r_c$ (nm) | 95% CI | $p_c$ (nm) | 95% CI | Valid replicates |
|---|---|---|---|---|---|---|---|---|---|---|
| ***Drosophila melanogaster*** | | | | | | | | | | |
| Mateo et al. 2019, rep1 | 700-kb ORCA region | 10 | Ulyanov et al. 2021, scHi-C | 4,472 | 20 | 244.19 | [215.58, 281.68] | 0.2671 | [0.2076, 0.3103] | 1000/1000 |
| Mateo et al. 2019, rep2 | 700-kb ORCA region | 10 | Ulyanov et al. 2021, scHi-C | 13,335 | 20 | 192.63 | [169.09, 224.97] | 0.2951 | [0.2305, 0.3426] | 1000/1000 |
| Mateo et al. 2019, merged | 700-kb ORCA region | 10 | Ulyanov et al. 2021, scHi-C | 17,807 | 20 | 199.83 | [180.61, 236.63] | 0.2864 | [0.2218, 0.3301] | 1000/1000 |
| Mateo et al. 2019, 2-kb rep1 | 130-kb ORCA; 2→10 kb | 10 | Ulyanov et al. 2021, scHi-C | 17,631 | 20 | 164.32 | [120.72, 298.57] | 0.3213 | [0.1541, 0.4027] | 997/1000 |
| ***Mus musculus* (mESC)** | | | | | | | | | | |
| Hafner et al. 2023, WT pooled | chr3 | 30 | Nagano et al. 2017, G1 scHi-C | 2,355 | 404 | 184.46 | [177.05, 190.71] | 0.1205 | [0.1088, 0.1338] | 1000/1000 |
| Hafner et al. 2023, WT pooled | chr3 | 30 | Li et al. 2023, scNanoHi-C (direct only) | 2,355 | 288 | 166.52 | [155.51, 175.83] | 0.1554 | [0.1388, 0.1759] | 1000/1000 |
| Hafner et al. 2023, WT pooled | chr3 | 30 | Lee et al. 2023, mESC scHi-C | 2,355 | 94 | 183.89 | [176.90, 188.98] | 0.2828 | [0.2619, 0.3090] | 1000/1000 |
| Hafner et al. 2023, WT pooled | chr6 | 30 | Nagano et al. 2017, G1 scHiC | 1,943 | 404 | 199.55 | [193.37, 211.63] | 0.1313 | [0.1177, 0.1460] | 1000/1000 |
| Hafner et al. 2023, WT pooled | chr6 | 30 | Li et al. 2023, scNanoHi-C (direct only) | 1,943 | 288 | 171.20 | [160.48, 180.20] | 0.1774 | [0.1560, 0.2029] | 1000/1000 |
| Hafner et al. 2023, WT pooled | chr6 | 30 | Lee et al. 2023, mESC scHi-C | 1,943 | 94 | 193.76 | [187.83, 198.84] | 0.2705 | [0.2458, 0.2973] | 1000/1000 |
| Takei et al. 2021, rep1 | 20 ROIs × 60 loci | 25 | Nagano et al. 2017, G1 scHiC | 201 | 404 | 168.38 | [162.40, 173.20] | 0.1229 | [0.1165, 0.1306] | 1000/1000 |
| Takei et al. 2021, rep1 | 20 ROIs × 60 loci | 25 | Li et al. 2023, scNanoHi-C (direct only) | 201 | 288 | 141.03 | [138.37, 143.57] | 0.1758 | [0.1658, 0.1876] | 1000/1000 |
| Takei et al. 2021, rep1 | 20 ROIs × 60 loci | 25 | Lee et al. 2023, mESC scHi-C | 201 | 94 | 154.73 | [149.74, 159.77] | 0.2934 | [0.2809, 0.3079] | 1000/1000 |
| Takei et al. 2021, rep2 | 20 ROIs × 60 loci | 25 | Nagano et al. 2017, G1 scHiC | 245 | 404 | 168.32 | [162.65, 173.13] | 0.1237 | [0.1173, 0.1308] | 1000/1000 |
| Takei et al. 2021, rep2 | 20 ROIs × 60 loci | 25 | Li et al. 2023, scNanoHi-C (direct only) | 245 | 288 | 141.20 | [138.57, 143.48] | 0.1766 | [0.1670, 0.1859] | 1000/1000 |
| Takei et al. 2021, rep2 | 20 ROIs × 60 loci | 25 | Lee et al. 2023, mESC scHi-C | 245 | 94 | 154.62 | [149.73, 159.54] | 0.2957 | [0.2850, 0.3079] | 1000/1000 |
| Takei et al. 2021, merged | 20 ROIs × 60 loci | 25 | Li et al. 2023, scNanoHi-C (direct only) | 446 | 288 | 141.13 | [138.59, 143.40] | 0.1763 | [0.1673, 0.1852] | 1000/1000 |
| Takei et al. 2021, merged | 20 ROIs × 60 loci | 25 | Lee et al. 2023, mESC scHi-C | 446 | 94 | 154.64 | [149.90, 159.31] | 0.2950 | [0.2858, 0.3057] | 1000/1000 |
| Huang et al. 2021, 129 allele | Sox2–super-enhancer | 5 | Li et al. 2023, scNanoHi-C (direct only) | 1,987 | 288 | 83.16 | [70.10, 94.45] | 0.2489 | [0.1454, 0.3666] | 1000/1000 |
| Huang et al. 2021, 129 allele | Sox2–super-enhancer | 5 | Lee et al. 2023, mESC scHi-C | 1,987 | 94 | 94.91 | [89.47, 98.78] | 0.2916 | [0.2198, 0.3778] | 1000/1000 |
| Huang et al. 2021, CAST allele | Sox2–super-enhancer | 5 | Nagano et al. 2017, G1 scHiC | 1,987 | 404 | 144.46 | [99.72, 373.17] | 0.0408 | [0.0080, 0.0874] | 977/1000 |

*Continued on next page*

Table S7 – continued from previous page

| FISH dataset | Region | Res. (kbp) | Hi-C reference | $n_{\text{FISH}}$ | $n_{\text{Hi-C}}$ | $r_c$ (nm) | 95% CI | $p_c$ (nm) | 95% CI | Valid replicates |
| --- | --- | --- | --- | --- | --- | --- | --- | --- | --- | --- |
| Huang et al. 2021, CAST allele | Sox2–super-enhancer | 5 | Li et al. 2023, scNanoHi-C (direct only) | 1,987 | 288 | 86.44 | [74.72, 95.79] | 0.2233 | [0.1357, 0.3420] | 1000/1000 |
| Huang et al. 2021, CAST allele | Sox2–super-enhancer | 5 | Lee et al. 2023, mESC scHi-C | 1,987 | 94 | 96.26 | [91.05, 99.82] | 0.2710 | [0.2015, 0.3632] | 1000/1000 |
| Murphy et al. 2024, pooled replicates | HoxA, chr6:52.090–52.350 Mb | 5 | Nagano et al. 2017, G1 scHiC | 26,128 | 404 | 93.71 | [76.51, 179.70] | 0.0663 | [0.0144, 0.1291] | 996/1000 |
| Murphy et al. 2024, pooled replicates | HoxA, chr6:52.090–52.350 Mb | 5 | Li et al. 2023, scNanoHi-C (direct only) | 26,128 | 288 | 68.55 | [53.12, 88.92] | 0.1438 | [0.0769, 0.1967] | 930/1000 |
| Murphy et al. 2024, pooled replicates | HoxA, chr6:52.090–52.350 Mb | 5 | Lee et al. 2023, mESC scHi-C | 26,128 | 94 | 71.26 | [58.09, 82.75] | 0.2796 | [0.1920, 0.3567] | 1000/1000 |

Res., genomic resolution; Valid, number of bootstrap replicates yielding a unique valid intersection out of 1,000. Nagano phase is G1, early-S, late-S/G2, post-M, or pre-M; blanks are not applicable to other Hi-C references. Point estimates are from the original pooled additive-count intersections, not bootstrap means. Confidence intervals are the 2.5th and 97.5th percentiles of accepted whole-cell bootstrap estimates and are conditional on a unique valid intersection. $p_c$ denotes operational contact recovery rather than a direct biochemical ligation probability. All 7 rows with no valid original intersection are retained without imputed estimates; Jensen is excluded.

### 5 Validation on synthetic contact networks

We performed three sets of numerical experiments to assess (i) the accuracy of joint inference from the pairwise contact fraction $p_2$ and transitivity $C$, including its sensitivity to the capture-kernel definition; (ii) its performance relative to alternative estimators on ideal and experimentally observed conformations; and (iii) its robustness to localization noise, finite sample size and missing loci. In all tests, synthetic scHi-C data were represented by binary undirected contact graphs rather than sequencing read counts, and edges were sampled independently conditional on the conformation.

#### 5.1 Recovery of known contact-detection parameters

**Simulation design.** We generated ideal Gaussian chains of $N = 70$ loci as described in Sec. 3, expressing distances in units of the RMS step length $b$. For a pair of loci separated by distance $d$, the probability of observing a scHi-C edge was

$$P_{\mathrm{rec}}(d) = \begin{cases} p_c \, \mathbf{1}_{\{d \le r_c\}}, & \text{hard cutoff,} \\ p_G \exp[-3d^2/(2r_G^2)], & \text{Gaussian kernel.} \end{cases} \tag{66}$$

Here $p_G$ is the peak recovery probability and $r_G$ is the root-mean-square width of the corresponding normalized three-dimensional Gaussian kernel. In both cases, inference was performed using a hard-cutoff model.

For each generating kernel, the input radius in units of $b$ was 0.5, 0.75, 1, 1.5 or 2, and the input probability was 0.05, 0.1, 0.25 or 0.5. For each of 30 repeats, 500 independent chain conformations were generated for scHi-C. The conformations and uniform random variates used for edge sampling were shared across parameter combinations and generating kernels within each repeat. A separate ensemble of 2,000 independent Gaussian chains served as the spatial (FISH) reference and was held fixed across repeats. The random seed was 20261208.

**Parameter inference and evaluation.** We computed $p_2$ and $C$ from pooled graph counts for both the synthetic scHi-C networks and the spatial reference. Under independent edge recovery with a hard cutoff, the population-level relations are $p_{2,\mathrm{H}} = p_c p_{2,\mathrm{F}}(r_c)$ and $C_{\mathrm{H}} = p_c C_{\mathrm{F}}(r_c)$. Candidate radii were obtained by solving

$$\frac{C_{\mathrm{F}}(r)}{p_{2,\mathrm{F}}(r)} = \frac{C_{\mathrm{H}}}{p_{2,\mathrm{H}}}, \tag{67}$$

and the recovery probability was estimated as $\widehat{p}_c = p_{2,\mathrm{H}}/p_{2,\mathrm{F}}(\widehat{r}_c)$. The reference radius grid contained 181 logarithmically spaced values from $0.15b$ to $10b$, supplemented by the five input radii. Crossings were located by interpolation in log radius and log observables. An estimate was considered admissible if exactly one grid-resolved solution satisfied $0 < \widehat{p}_c \le 1$. Networks lacking edges, connected triples or closed triples, and networks with no admissible crossing or multiple admissible crossings, were recorded as unsuccessful. No boundary estimates were imposed. As a control, the inference was repeated using the semi-analytical finite-chain reference (Sec. 2).

For hard-cutoff generation, the inferred parameters were compared with $r_c$ and $p_c$. To assess sensitivity to the kernel definition, we compared the cutoff inferred from Gaussian-generated networks with the input width $r_G$, and the inferred recovery probability with the mean recovery probability inside that width:

$$\bar{p}_G = p_G \, \mathbb{E}\left[ \exp\left( -\frac{3d^2}{2r_G^2} \right) \middle| \, d \le r_G \right]. \tag{68}$$

The expectation was evaluated using the propagator in Eq. (4), weighting each contour separation $s$ by the number of unordered pairs $N - s$. This reference is independent of the inferred parameters. Because the Gaussian kernel also permits recovery beyond $r_G$, neither comparison constitutes an exact recovery test of the Gaussian parameters or a conversion between kernel definitions.

**Results.** Figure S7 shows the results obtained using the independent spatial reference. Of 600 inversions per generating kernel, 572 (95.3%) were successful for hard-cutoff generation and 528 (88.0%) for Gaussian generation; all unsuccessful cases lacked closed triples. Among successful inversions, the median absolute relative errors in radius and recovery probability were 1.7% and 3.3%, respectively, for hard-cutoff generation. The corresponding deviations from $r_G$ and $\bar{p}_G$ were 10.2% and 10.0% for Gaussian generation. Deviations were larger at small input radii and low recovery probabilities, where closed triples were rare and conditioning on successful inversions could introduce selection bias. The finite-chain reference gave similar results. The plotted intervals represent the 16th and 84th percentiles of admissible estimates across repeats, rather than confidence intervals for the median.

#### 5.2 Comparison with alternative capture-radius estimators

**Simulation design.** We compared four estimators on three conformational ensembles: an ideal Gaussian polymer, experimental *Drosophila* ORCA traces [13], and mouse embryonic stem cell (mESC) ORCA traces of the *Hoxa* region [16]. The *Drosophila* dataset (wild type, replicate 1) comprised 4,472 traces of 70 loci sampled every 10 kb; the mESC dataset (2i, replicate 1) comprised 2,528 traces of 52 loci sampled every 5 kb after filtering. Duplicate localizations were resolved by retaining the highest-intensity observation in the former dataset and excluding ambiguous observations in the latter. Traces with fewer than three usable loci were discarded. Missing loci were not imputed.

The ideal Gaussian ensemble contained 4,472 independent chains of 70 loci, with independent Cartesian increments of variance $b^2/3$, using the RMS step length $b = 170.825$ nm calibrated from the *Drosophila* reference. Each of the three ensembles was randomly split into two equally sized, disjoint pools: a fixed spatial reference and a pool for synthetic scHi-C generation.

In contrast to the kernel-sensitivity experiment above, the comparison between estimators was restricted to hard-cutoff generation:

$$Q(d) = p_c \, \mathbf{1}_{\{d \leq r_c\}}, \tag{69}$$

with $r_c = 150$ nm and $p_c = 0.1$ in all three ensembles. The number of synthetic scHi-C traces was varied over 20, 50, 100, 200, 500, and 1,000, with an additional sample size of 2,000 for the ideal polymer and *Drosophila*. In each of 30 repeats, conformations were sampled without replacement from the held-out pool, using nested subsets of increasing size. All estimators were applied to the same synthetic networks and the spatial reference remained fixed. No additional noise or locus dropout was introduced.

**Parameter inference and evaluation.** The joint estimator ($p_2 + C$) used Eq. (67), with the empirical spatial reference curves evaluated on a grid from 20 to 1,000 nm in steps of 10 nm. A unique admissible solution was identified by linear interpolation.

The direct $P(s)$ estimator fitted the absolute contact probability using a Gaussian polymer and a hard cutoff (Sec. 4.6). The RMS step length $b$ was calibrated independently by least-squares fitting of the pooled spatial contact fraction over radii between 50 and 1,000 nm, including for the ideal polymer. The resulting values were 171.24, 170.83 and 93.16 nm for the ideal polymer, *Drosophila* and mESC, respectively. The radius and recovery probability were estimated by maximizing the binomial composite likelihood of edge observations at each genomic separation, using the number of eligible pair observations as the denominator. Fits at parameter bounds or failing to converge were excluded.

The correlation-based estimator maximized the Pearson correlation between pooled synthetic scHi-C and spatial proximity maps on the same radius grid. To characterize the flatness of the objective, we also recorded the span of radii whose correlation was within 0.01 of the maximum. This span is a descriptive sensitivity measure, not a confidence interval.

The dip-based estimator of Polovnikov and Starkov [20] was applied to the two experimental ensembles using functions from the authors' repository (`https://github.com/kipolovnikov/loop-density-hic`, commit `bef90aa`). The logarithmic derivative of $P(s)$ was computed by finite differences in log–log coordinates and smoothed with a Gaussian filter of standard deviation one sampling interval of the derivative array. We searched the first 20 derivative values (20–210 kb for *Drosophila* and 10–105 kb for mESC). The theoretical grid comprised loop periods $T = 20, 25, \ldots, 600$ kb and 81 logarithmically spaced values of $v_0$ from 0.05 to 50 kb; theoretical minima were evaluated between 1 and 300 kb at 0.2 kb intervals. The objective was $10^{-4}(s_{\min}^{\text{th}} - s_{\min}^{\text{obs}})^2 + (y_{\min}^{\text{th}} - y_{\min}^{\text{obs}})^2$, with $s$ expressed in kb and $y = \mathrm{d}\log P/\mathrm{d}\log s$. We required positive contact probabilities throughout the search window, a minimum at least two samples from either endpoint, a decrease and subsequent recovery in $y$ of at least 0.1, an objective below 0.01, and an optimum away from the parameter-grid boundaries. The radius was calculated as $\widehat{r}_G = (b/\sqrt{\Delta})\sqrt{3\widehat{v}_0/2}$, where $\Delta$ is the genomic sampling step in kb. The original Gaussian radius definition was retained without conversion to a hard cutoff. The dip-based method was not applied to the ideal polymer, which has no loop extrusion.

For each sample size, the inferred parameters were normalized by their generating values $r_c$ and $p_c$. For the dip-based estimator, $\widehat{r}_G/r_c$ compares characteristic length scales defined by different kernels. The plotted estimates and intervals are the medians and 10th–90th percentiles over admissible repeats. Repeats characterize within-ensemble sampling variability rather than independent biological replicates.

**Results.** Figure S8 shows how the inferred parameters depend on the size of the scHi-C sample. At 1,000 traces, all three cutoff-based estimators recovered radii close to the generating value for the ideal polymer (150–152 nm), and both estimators of $p_c$ recovered the input probability to within 2%. In contrast, the direct Gaussian-polymer $P(s)$ fit yielded radii of 475 and 379 nm for *Drosophila* and mESC, respectively, accompanied by underestimated recovery probabilities (0.012 and 0.037). These deviations persisted with increasing sample size, consistent with misspecification of the polymer model rather than finite-sample error (see Sec. 4.7).

For the same experimental ensembles, median radii obtained using the joint estimator were 145 and 150 nm, with recovery probabilities of 0.096 and 0.101, respectively. The correlation method yielded radii of 160 and 150 nm, but did not estimate $p_c$. At 1,000 traces, the median widths of the near-optimal correlation intervals were 120, 80 and 50 nm for the ideal polymer, *Drosophila* and mESC, respectively. At 20 traces, the joint estimator returned admissible solutions in 21, 16 and 29 of 30 repeats, respectively; the plotted intervals exclude unsuccessful inversions.

No *Drosophila* realizations satisfied the dip-method criteria. For mESC, 7 of 30 realizations at 1,000 traces satisfied these criteria, yielding a median radius of 206 nm. In the expected $P(s)$ curve, obtained by averaging $Q(d)$ over the held-out conformations without Bernoulli sampling, the minimum within the primary mESC search window occurred at its upper endpoint. Extending the window to 140 kb revealed a local minimum near 110 kb, but the theoretical fit reached the upper $T$-grid boundary. Thus, this feature alone did not establish an admissible extrusion-based radius estimate for the region analyzed.

#### 5.3 Sensitivity to localization noise, sample size and missing loci

**Simulation design.** We assessed the sensitivity of the joint estimator on ideal Gaussian chains with $N = 70$, $r_c/b = 1$ and $p_c = 0.1$. Both generation and inference used the hard-cutoff kernel. For each of 30 repeats, independent spatial and scHi-C ensembles were generated, with baseline sizes of 2,000 spatial traces and 500 scHi-C traces. Each perturbation was varied separately, keeping the other parameters fixed. Nested subsets and common random variates were used across perturbation levels within a repeat. The random seed was 20261209.

We considered three perturbations:

- *Localization noise.* Independent Gaussian displacement errors of zero mean and standard deviation $\sigma$ were added to each Cartesian coordinate of the spatial reference, with $\sigma/b = 0$, 0.1, 0.25, 0.5, 0.75 or 1. The root-mean-square three-dimensional displacement is $\sqrt{3}\sigma$. The scHi-C networks were generated from unperturbed chains.

- *Sample size.* The number of spatial traces was varied over 20, 50, 100, 200, 500, 1,000 and 2,000, keeping the scHi-C sample size fixed at 500. The same sample sizes were tested for scHi-C, keeping the spatial sample size fixed at 2,000.

- *Missing loci.* Spatial loci were independently removed with probability $\mu = 0$, 0.1, 0.2, 0.4, 0.6 or 0.8. Original genomic indices were retained without imputation or renumbering. Traces with fewer than three detected loci were excluded.

**Parameter inference and evaluation.** For each perturbation, the spatial reference was recalculated on a uniform radius grid from $0.15b$ to $5b$ with spacing $0.025b$, and Eq. (67) was solved without fitting $b$. The pair fraction was normalized by the number of observable pairs in retained traces (Eq. (57)), and transitivity was calculated from pooled triple counts. Under independent locus deletion, these pooled observables are preserved at the population level (Sec. 4.3), although their finite-sample uncertainty may increase. Estimates were normalized by $r_c$ and $p_c$, and summarized by medians and 16th–84th percentiles across admissible repeats.

**Results.** Figure S9 shows that localization noise systematically increased the median inferred radius, by approximately 5% at $\sigma/b = 0.25$ and 17% at $\sigma/b = 0.5$. Reducing the scHi-C sample size increased uncertainty more strongly than reducing the spatial sample size. At 20 scHi-C traces, two of 30 repeats lacked closed triples and yielded no solution. Independent removal of up to 80% of spatial loci produced little systematic change: at the highest missing fraction, median estimates of both parameters remained within 3% of their true values. These results characterize robustness under the tested Gaussian-chain model and input parameters; they do not establish robustness to systematic locus-detection biases or correlated recovery of scHi-C edges.

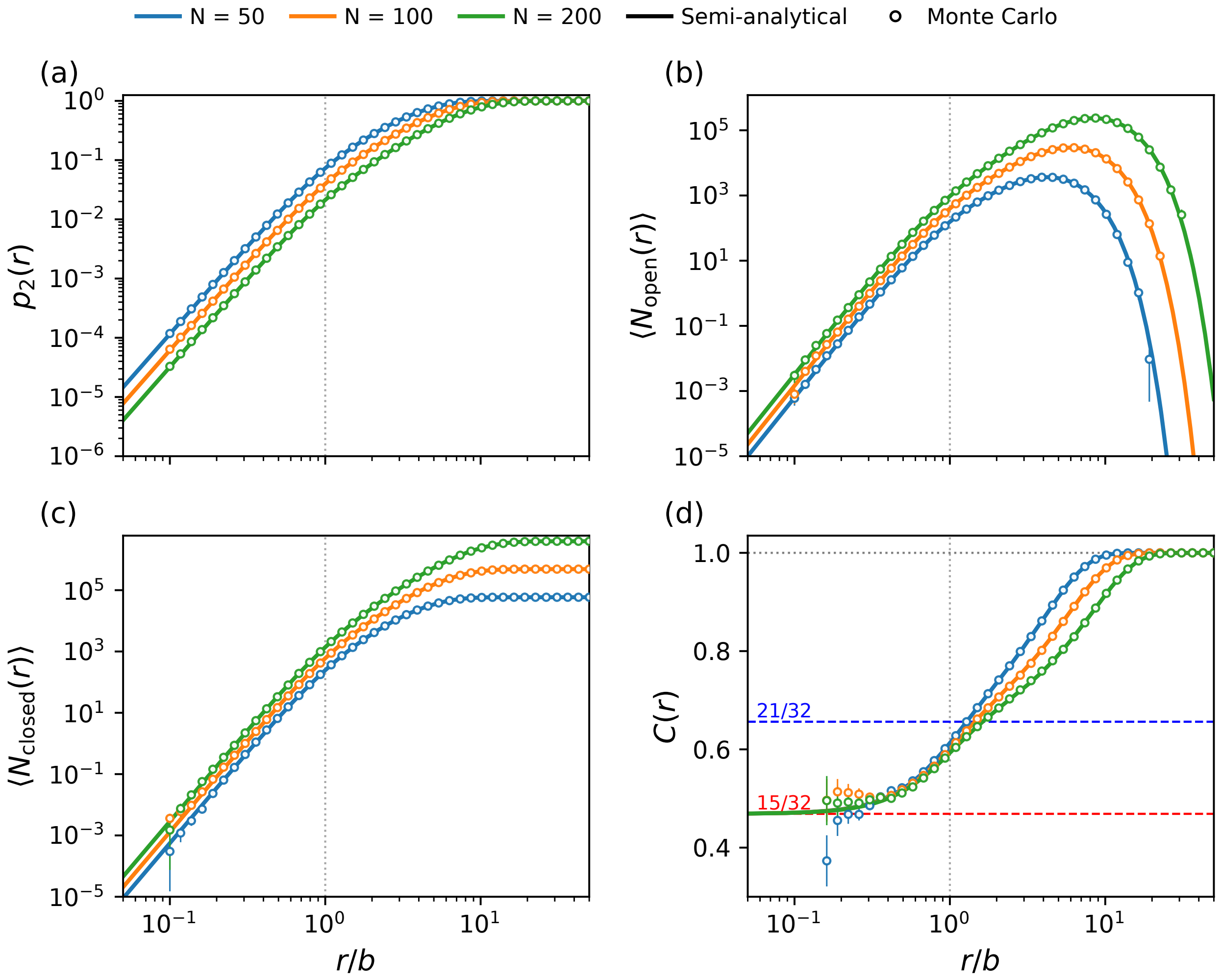



**Supplementary Figure S1.** Numerical validation of the Gaussian-chain model for $N = 50$, 100, and 200 monomers. (a) Pair-contact fraction; (b) mean open-triple count; (c) mean closed-triple count; (d) pooled transitivity. Solid lines show the semi-analytical results, and symbols show direct Monte Carlo estimates with one standard error. Zero counts are not shown on logarithmic axes; transitivity estimates are shown when at least 100 conformations contain a connected triple. The horizontal dashed lines in (d) mark the discrete- and continuous-chain limits.

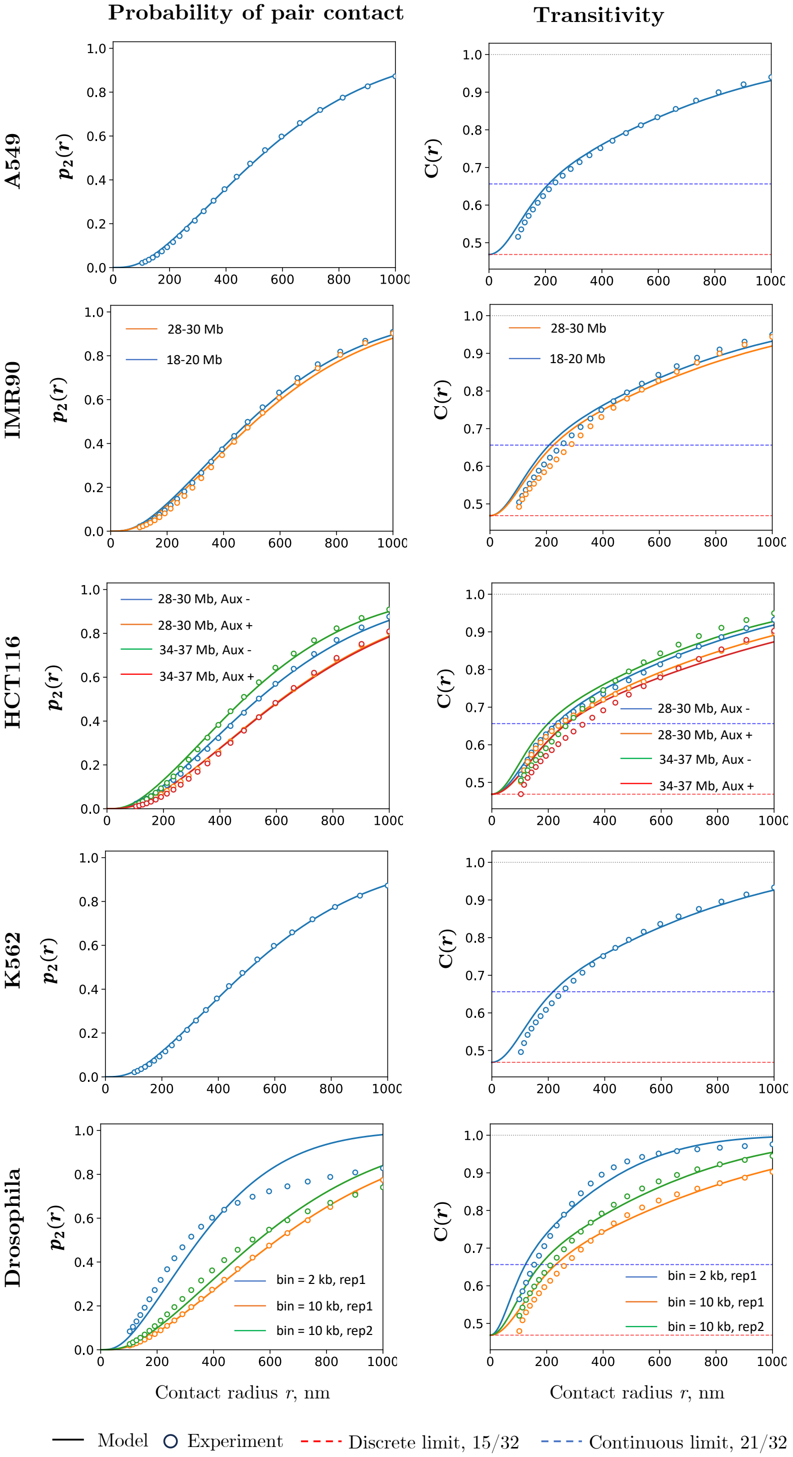


**Supplementary Figure S2.** Comparison of experimental FISH contact-network statistics with the ideal Gaussian-chain reference for all cell-type groups considered in the human and *Drosophila* calibration. Rows show A549, IMR90, HCT116, K562 and *Drosophila*, respectively. Left: pooled pair-contact fraction $p_2(r)$. Right: mean transitivity $\overline{C}(r)$ (symbols), compared with the analytical pooled-transitivity curve (solid lines). The effective Gaussian step lengths $b_2$ and $b_3$ were fitted separately to the pair and transitivity observables, respectively. Colors distinguish genomic regions, experimental conditions or replicates, as indicated. Horizontal dashed lines mark the discrete (15/32) and continuous-chain (21/32) transitivity limits. The corresponding fitted parameters are listed in Table S4.

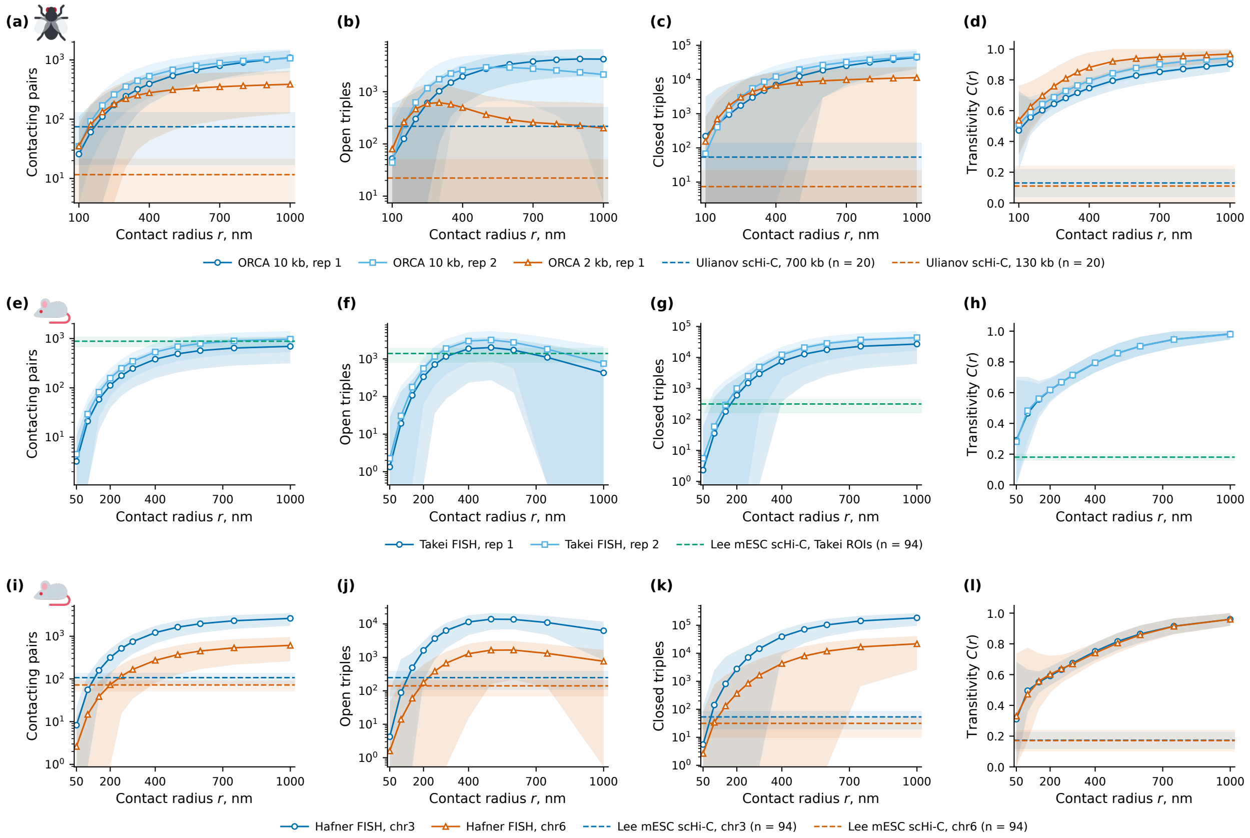


**Supplementary Figure S3.** Contact-network statistics for Drosophila ORCA and Ulianov et al. single-cell Hi-C (top row), Takei et al. 2021 DNA seqFISH+ and Lee et al. 2023 mESC scHi-C (middle row), and Hafner et al. 2023 DNA-FISH and Lee et al. 2023 mESC scHi-C (bottom row): (a, e, i) contacting pairs, (b, f, j) open triples, (c, g, k) closed triples and (d, h, l) transitivity. Imaging curves depend on the contact radius; dashed lines indicate scHi-C values for the corresponding genomic intervals. Solid curves and shaded bands show mean $\pm$ 1 SD across imaging traces; dashed lines and bands show mean $\pm$ 1 SD across scHi-C cells.

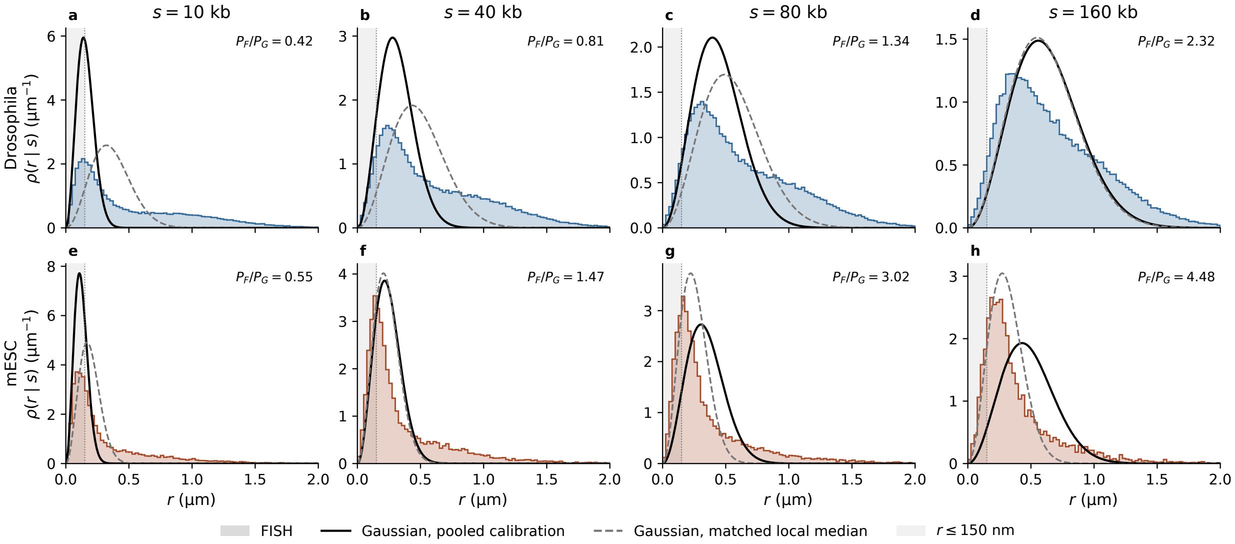


**Supplementary Figure S4.** Radial distance distributions at fixed genomic separations in *Drosophila* (a–d) and mESC (e–h). Histograms pool all eligible locus pairs in the held-out FISH traces at the indicated separation (25 nm bins). Solid lines show Eq. (64) with $b = 170.83$ and 93.16 nm, respectively, calibrated from pooled contact statistics; dashed lines match the empirical median at each separation separately. The shaded region indicates $r \leq 150$ nm. Values in each panel denote the ratio of empirical and globally calibrated Gaussian contact probabilities integrated over this region. The plotted range is truncated at 2 $\mu$m for visibility; all finite distances are retained in the normalization and probability estimates.

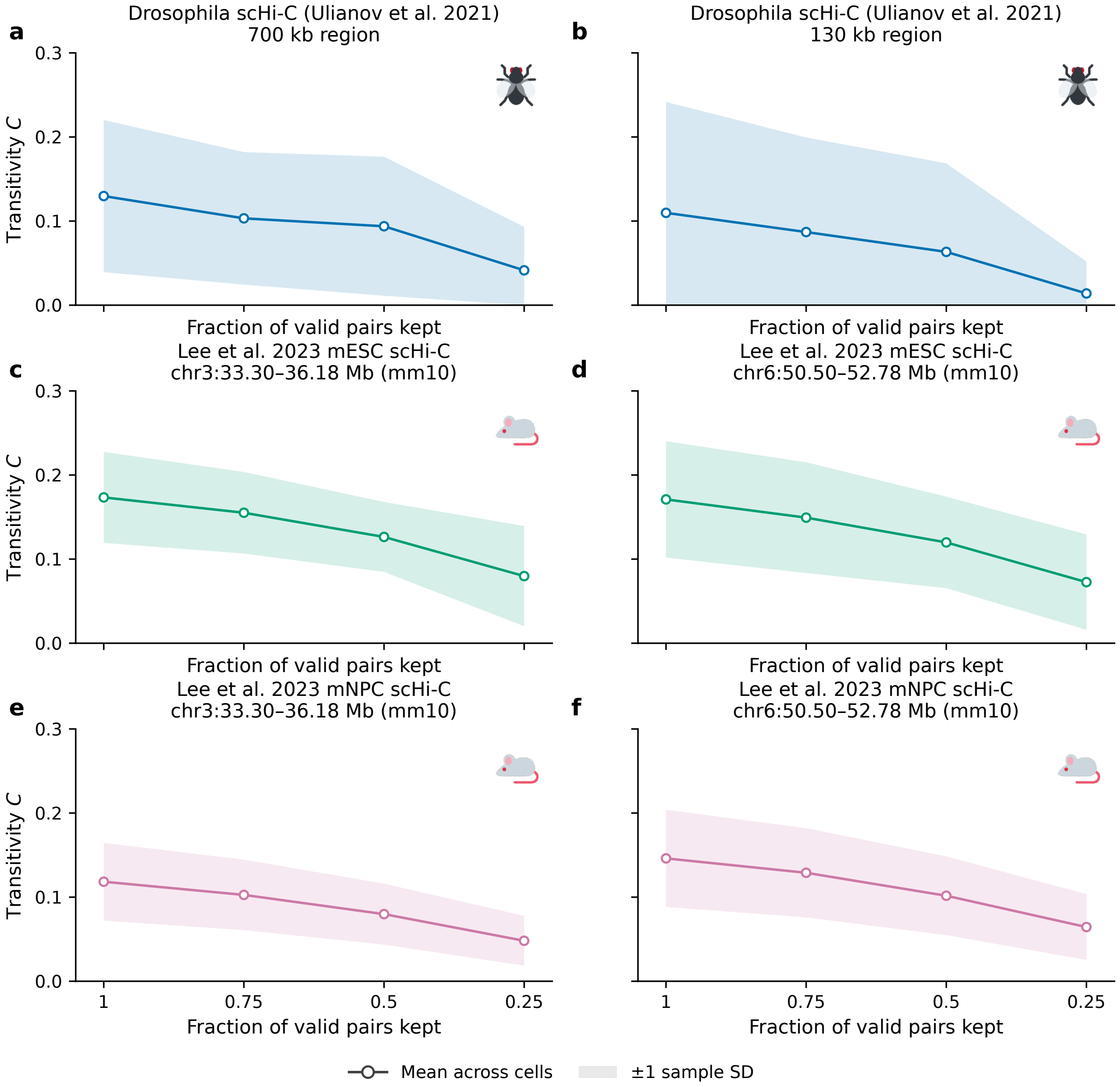


**Supplementary Figure S5.** Transitivity as a function of the retained fraction of valid read pairs in Drosophila snHi-C: (a) the 700-kb region, (b) the 130-kb region and Lee et al.: (c) Sox2 region in ESC (d) HoxA region in NPC. Lines and shading show the mean and standard deviation across cells

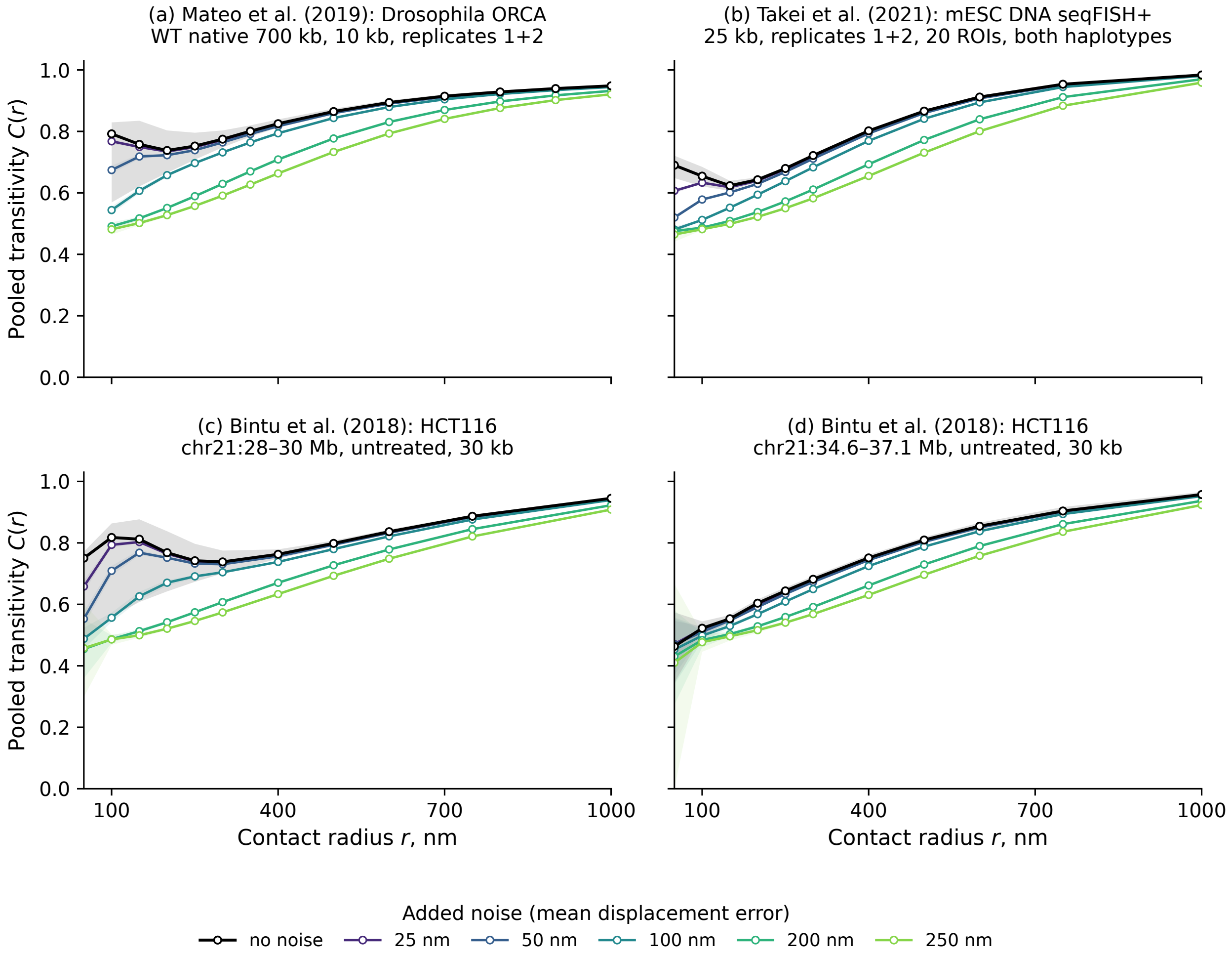



**Supplementary Figure S6.** Effect of added localization noise on transitivity in (a) Drosophila ORCA traces merged replicates 700kbp region, (b) mESC DNA seqFISH+ traces merged replicates averaged across 20 ROIs and (c,d) Bintu et al. HCT116 Aux- regions 28-30Mb and 34.6-37.1Mb respectively. The curves correspond to nominal mean displacement errors of 0, 25, 50, 100, 200 and 250 nm; 0 nm denotes no added noise.

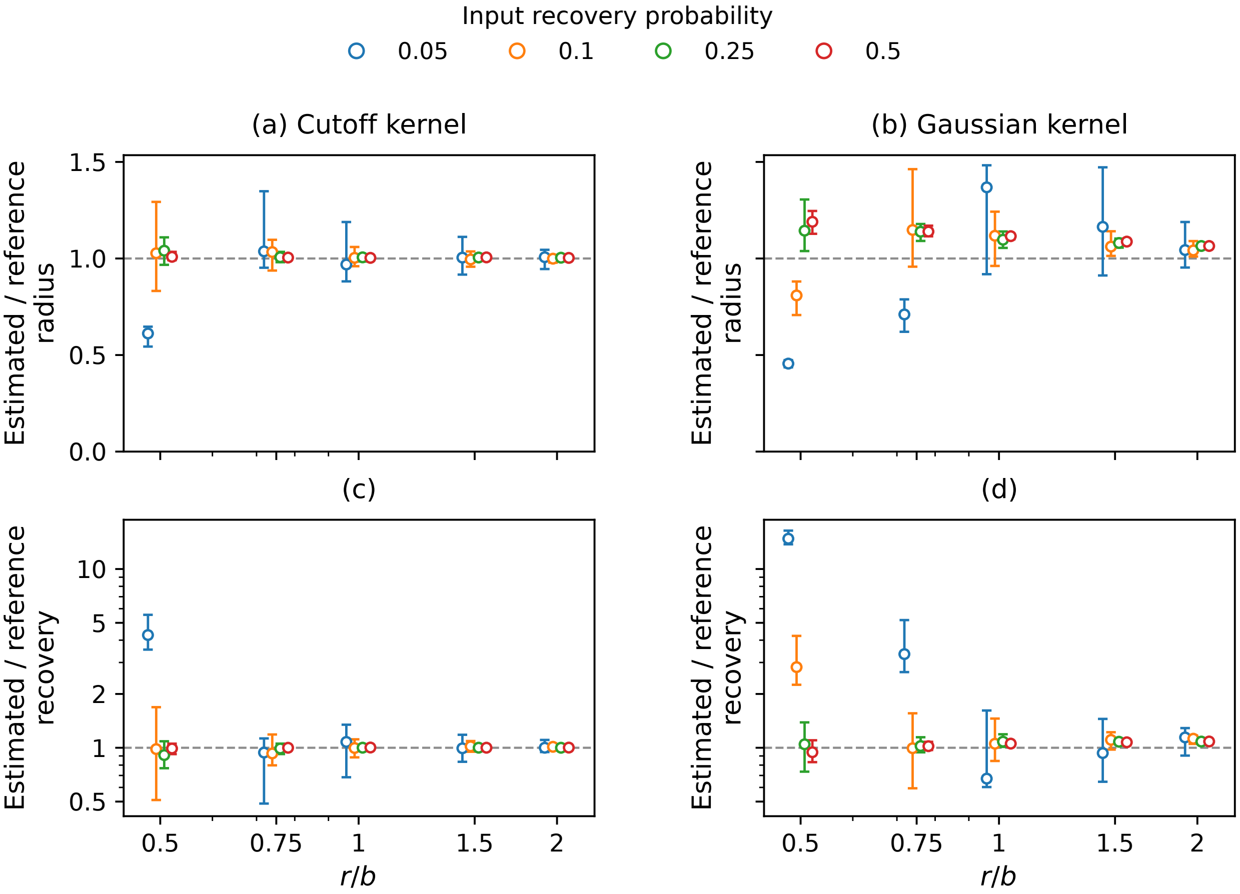


**Supplementary Figure S7.** Recovery of contact-detection parameters from synthetic Hi-C networks generated on Gaussian chains. The left column (a,c) shows cutoff generation and cutoff inference; the right column (b,d) shows Gaussian generation and cutoff inference. The inferred radius and probability are normalized by the input cutoff parameters or by $r_G$ and $\bar{p}_G$, respectively. Colors indicate the input recovery probability (peak probability for Gaussian generation). Symbols show medians and error bars the 16th and 84th percentiles of successful estimates across 30 repeats. Dashed lines mark unity.

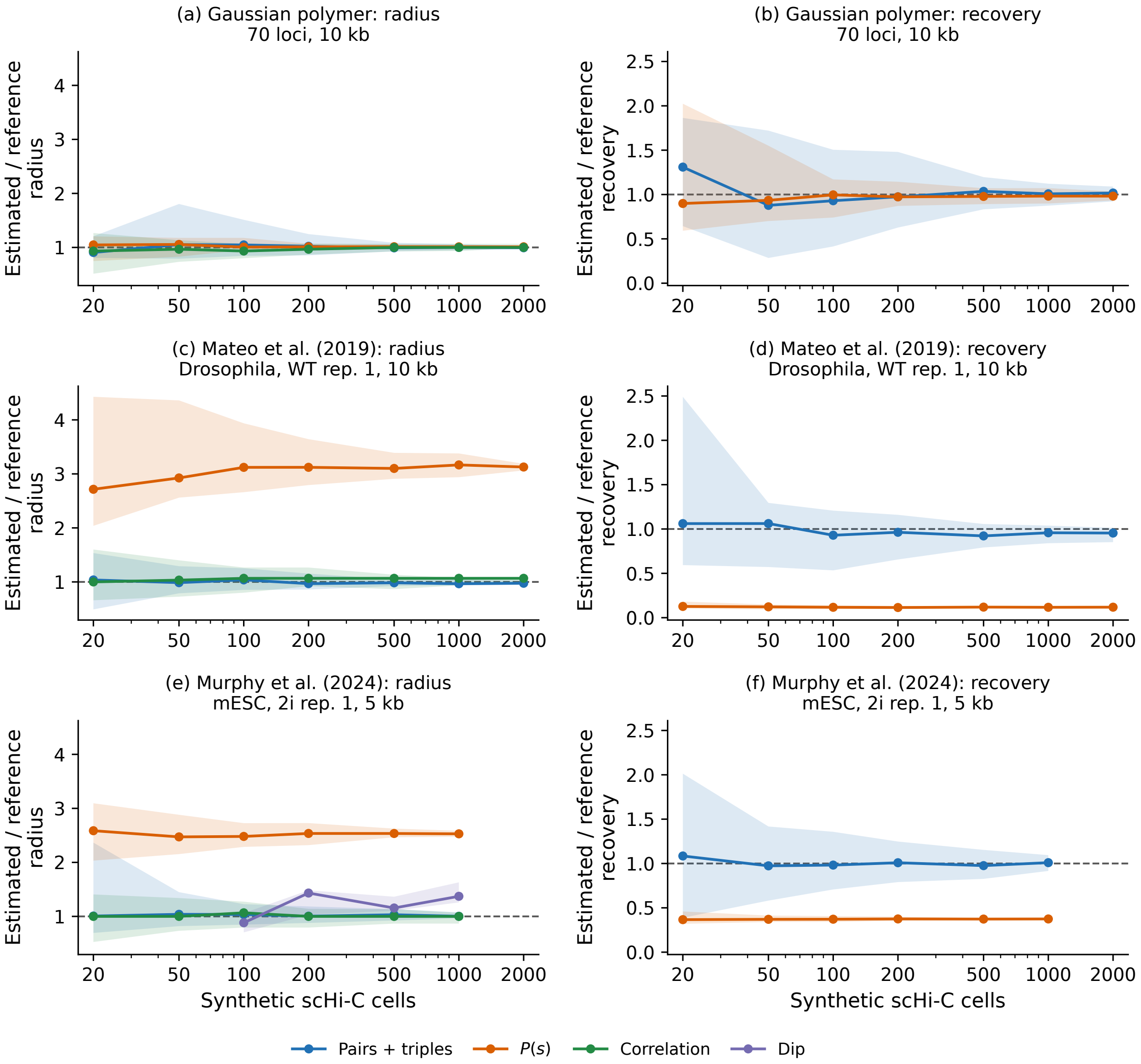


**Supplementary Figure S8.** Comparison of capture-parameter estimators on synthetic scHi-C networks generated from an ideal Gaussian polymer (a,b), *Drosophila* ORCA traces (c,d), and mESC ORCA traces (e,f). All networks were generated using a hard-cutoff kernel with $r_c = 150$ nm and $p_c = 0.1$. Left: inferred radius normalized by the generating radius. Right: inferred recovery probability normalized by $p_c$. Symbols and shaded regions show medians and 10th–90th percentiles of admissible estimates across 30 repeats, respectively. Dashed lines mark unity. Dip estimates are shown only for sample sizes with admissible solutions and retain the original Gaussian radius definition. The dip method was not applied to the ideal polymer. Neither the correlation nor the dip method estimates $p_c$.

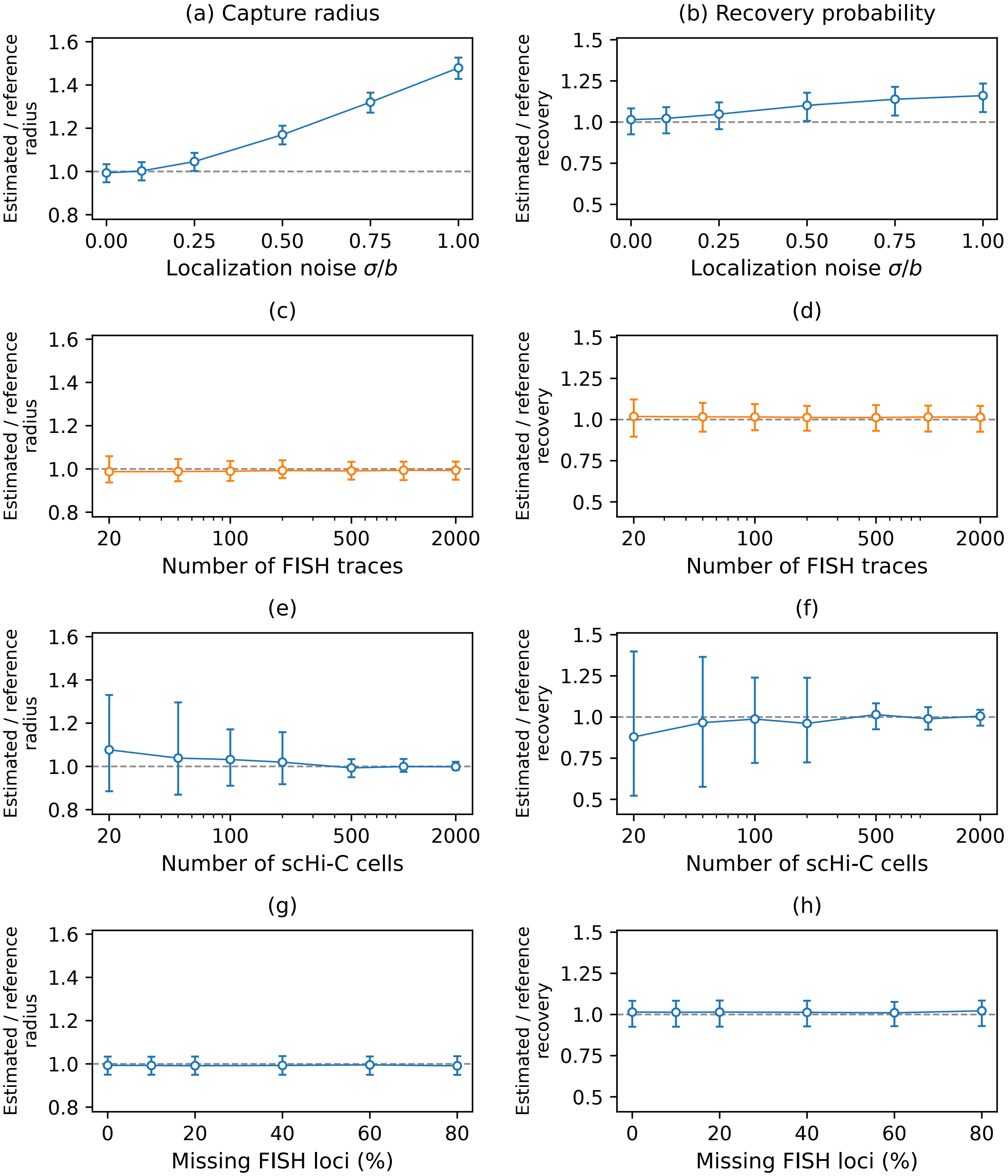


**Supplementary Figure S9.** Sensitivity of inferred contact-detection parameters to localization noise, sample size and missing loci. Both the generating and fitted kernels are hard cutoffs, with $N = 70$, $r_c/b = 1$ and $p_c = 0.1$. (a,b) Per-coordinate localization noise $\sigma/b$; (c,d) number of spatial traces; (e,f) number of Hi-C cells; (g,h) fraction of independently removed spatial loci. The baseline sample sizes are 2000 spatial traces and 500 Hi-C cells. Symbols and error bars show medians and the 16th and 84th percentiles of successful estimates across 30 repeats. Dashed lines indicate the true values.

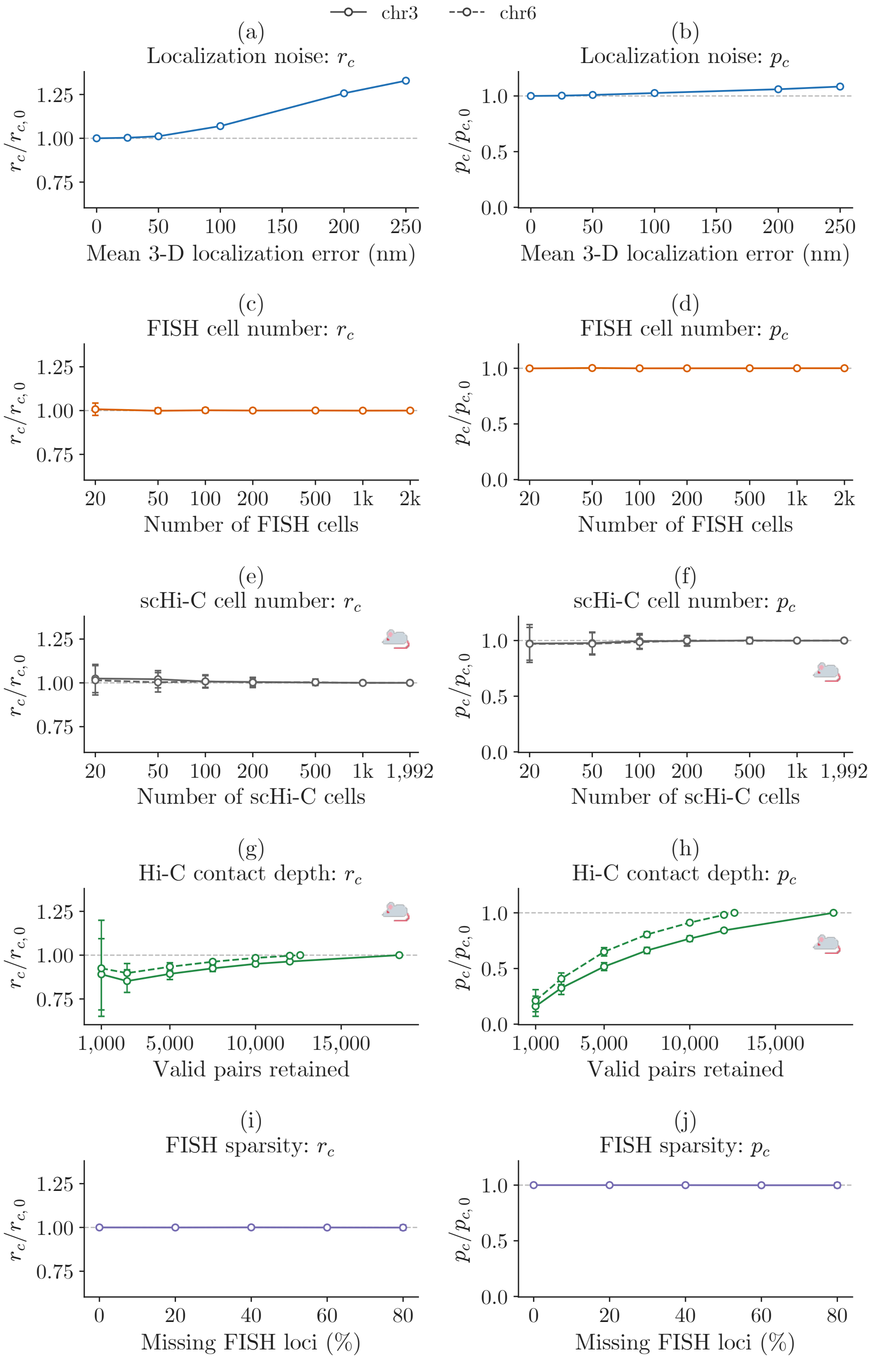


**Supplementary Figure S10.** Sensitivity of inferred capture radius (left) and contact recovery probability (right). Estimates are normalized by the corresponding unperturbed baseline. Points and error bars show the mean and one standard deviation over unique admissible solutions from 100 repeats. (a,b) Added Gaussian localization noise; (c,d) subsampling spatial traces; (i,j) random removal of loci. These panels use HCT116 34–37 Mb Aux− spatial traces and a fixed synthetic Hi-C comparator generated from independent traces. (e,f) Subsampling QC-passing scHi-C cells from Nagano et al. (2017); (g,h) downsampling matched-region valid read pairs in a fixed cohort of 94 mESC cells from Lee et al.[10].
